# Infraslow dynamics track subjective experience during NREM sleep

**DOI:** 10.64898/2026.12.03.771009

**Authors:** Davide Marzoli, Francesco Pietrogiacomi, Adriana Michalak, Damiana Bergamo, Ruggero Basanisi, Valentina Elce, Guillaume Y. T. Legendre, Róbert Bódizs, Giulio Bernardi

## Abstract

The physiological processes underlying sleep-related variations in conscious experience remain poorly understood. During NREM sleep, noradrenergic activity fluctuates over infraslow timescales, modulating thalamocortical excitability and spindle activity and potentially organizing subjective experience. Using serial awakenings across 196 nights in 44 participants, we show that infraslow spindle dynamics track autonomic physiology and subjective experience. Stronger infraslow fluctuations were associated with autonomic changes, shallower perceived sleep, and a minimal conscious state lacking reportable experiential content. This state appeared to lie along a continuum of conscious experience, with progressively weaker infraslow fluctuations associated with increasingly immersive perceptual experiences. By contrast, posterior slow waves distinguished unconsciousness from all forms of conscious experience but did not track dream immersion, whereas spindle density mirrored the experiential gradient associated with infraslow dynamics. Thus, distinct NREM dynamics organize complementary dimensions of sleep consciousness, dissociating the depth and richness of experience from whether consciousness is present at all.

## Introduction

Changes in subjective experience during sleep have traditionally been interpreted in relation to discrete physiological states, particularly the distinction between rapid eye movement (REM) and non-REM (NREM) sleep ^1^. In this classical framework, the relatively activated brain state of REM sleep has been associated with vivid dreaming, whereas the slower, more synchronized activity of NREM sleep has been associated with less vivid or even absent conscious experience. Although this framework captures major differences in brain physiology and consciousness, subjective experience varies substantially within individual sleep stages, indicating that conventional staging approaches provide only a coarse description of the neural processes shaping sleep experience ^2^. This variability is particularly evident during NREM stage 2 (N2), which accounts for approximately half of human sleep and exhibits remarkable physiological and phenomenological heterogeneity. Within N2, subjective experience spans vivid dreaming, thought-like mentation, and apparent unconsciousness ^3,4^. Moreover, perceived sleep depth fluctuates markedly but does not vary monotonically with conscious experience, as both immersive dreaming and apparent unconsciousness can be experienced as similarly deep states of sleep ^5,6^.

Recent work has begun to identify the electrophysiological correlates of these fluctuations. Perceived sleep depth is primarily associated with changes in cortical activation, with greater high-frequency EEG activity (> 20 Hz) accompanying shallower subjective sleep ^5–7^. By contrast, low-frequency slow-wave activity (0.5–4 Hz), reflecting the bistable alternation of cortical neuronal populations between active (*up*) and silent (*down*) states, shows little relationship with perceived sleep depth ^5^. In parallel, the occurrence of conscious experience during NREM sleep has been consistently linked to local reductions in slow-wave activity, particularly over posterior cortical regions ^8–10^, while evidence for a role of high-frequency activity has been less consistent ^11^. Together, these findings suggest that distinct, though interacting, neural processes may contribute to determining whether conscious experience occurs and how sleep is subjectively perceived. What regulates shifts between these activity patterns over time, however, remains unclear.

A promising candidate driver of these fluctuations is the dynamic modulation of arousal systems during sleep. The locus coeruleus–noradrenergic (LC–NA) system, long recognized as a key regulator of arousal and cognitive state during wakefulness, is increasingly understood to remain actively engaged during NREM sleep. Recent work has shown that LC activity undergoes infraslow oscillations on a ∼50-s timescale during N2 sleep, coordinating fluctuations in autonomic activity, arousability, and memory consolidation ^12,13^. Through its widespread projections, the LC modulates thalamocortical excitability, suppressing the generation of sleep spindles—brief thalamocortical oscillations in the *sigma* frequency range (∼10–16 Hz)—during periods of increased noradrenergic tone. These LC dynamics can be tracked non-invasively through infraslow fluctuations in sleep spindle activity (ISFs; ∼0.02 Hz), which are thought to reflect cyclical changes in LC activity and thalamocortical excitability ^14,15^. By continuously modulating arousal level and cortical excitability within N2 sleep, these infraslow dynamics provide a plausible physiological mechanism through which moment-to-moment changes in subjective experience may arise.

Here, we tested this hypothesis using a large high-density (hd-)EEG serial-awakening dataset densely sampling N2 sleep. This unique dataset allowed us to examine whether variations in ISF dynamics across individual pre-awakening periods track perceived sleep depth and the presence and phenomenological quality of conscious experience. We further detected individual spindles and slow waves to determine how these canonical NREM oscillations complement infraslow dynamics in accounting for variations in subjective experience.

## Results

We analyzed data from 44 healthy adults (23 males, 21 females; age 26.3 ± 3.9 years) who participated in one or two overnight serial-awakening studies combining 256-channel hd-EEG, EOG, EMG, and ECG recordings. Following each awakening, participants rated their perceived sleep depth and described their mental activity immediately preceding awakening using structured questionnaires and free verbal reports. Overall, the dataset included 196 overnight recordings and 1,024 awakenings from N2 sleep.

Unless otherwise specified, statistical analyses were performed using generalized linear mixed-effects (GLME) models including *participant* as a random effect and controlling for time of night, experimental night (to account for habituation), and study protocol as fixed effects.

### Phase-dependent organization of N2 infraslow dynamics

To characterize infraslow dynamics, we first detected sleep spindles (Supplementary Fig. S1-S3), identified their spectral peaks, and used individualized fast-spindle frequency ranges to derive continuous measures of spindle activity over the 6 min preceding each awakening (Supplementary Fig. S4-S6). These measures revealed the expected periodic modulation of *sigma*-band activity at infraslow frequencies, characterized by alternating periods of stronger and weaker spindle expression (Fig. 1a). We then examined whether these ISFs reproduced the characteristic physiological organization of the N2 continuity–fragility cycle ^12–14^. Specifically, we assessed the timing of spontaneous K-complexes, large-amplitude arousal-related slow waves (<2 Hz), together with cardiac autonomic and muscular markers of peripheral arousal. Consistent with previous observations, K-complexes, heart-rate surges, and transient muscular activity spikes preferentially occurred along the descending phase of the ISF cycle (Rayleigh tests, all P < 0.0001; Fig. 1). Together, these findings indicate that the detected ISFs captured the expected temporal organization of central and peripheral arousal-related events during N2 sleep.

**Figure 1.**
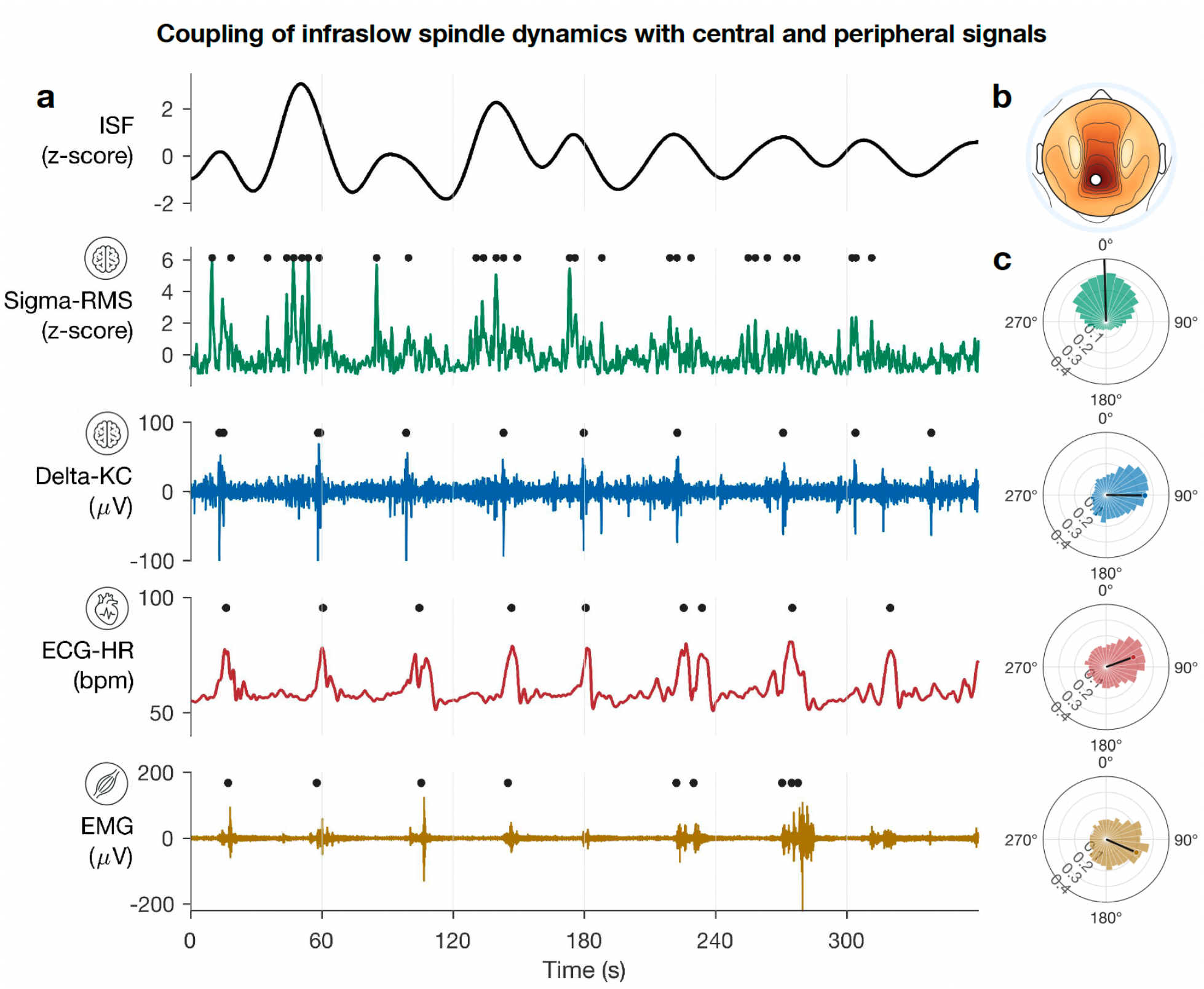
Representative infraslow dynamics across central and peripheral physiological signals. **a**, Representative 6-min segment illustrating the temporal relationship between the infraslow fluctuation of spindle activity (ISF) and central and peripheral physiological signals during NREM sleep. From top to bottom: ISF derived from sigma-band root-mean-square (RMS) activity shown for the parietal electrode with maximal activity (z-score); low-frequency/K-complex activity shown for a medial frontal electrode; heart rate (HR) derived from the ECG; and EMG activity. Black dots indicate detected events (spindles, K-complexes, HR surges, EMG spikes) used for the phase analyses shown in c. b, Scalp topography of sigma-band RMS amplitude, averaged across all pre-awakening periods, showing a predominant posterior distribution. The white dot indicates the parietal electrode with maximal sigma-band RMS amplitude, selected for extraction of the ISF signal. c, Circular distributions showing the occurrence of detected spindles, K-complexes, HR surges, and EMG spikes as a function of ISF phase. Angles indicate phase within the ISF cycle, with 0° corresponding to the ISF peak and 180° to the trough. Radial axes indicate event probability.

### Infraslow dynamics track trial-to-trial variations in physiological state

Next, we examined whether overall variations in ISF expression across individual pre-awakening periods tracked corresponding variations in physiological state (Fig. 2; Supplementary Fig. S7). To this end, we quantified two complementary properties of the ISFs: their relative power, defined as the proportion of infraslow spectral power between 0.006 and 0.03 Hz relative to the full 0.006–0.06 Hz range, and their power-weighted mean frequency (spectral centroid). Because these measures yielded largely convergent results, we focus hereafter on relative power as an index of ISF strength, with corresponding weighted-frequency analyses reported in Supplementary Materials.

**Figure 2.**
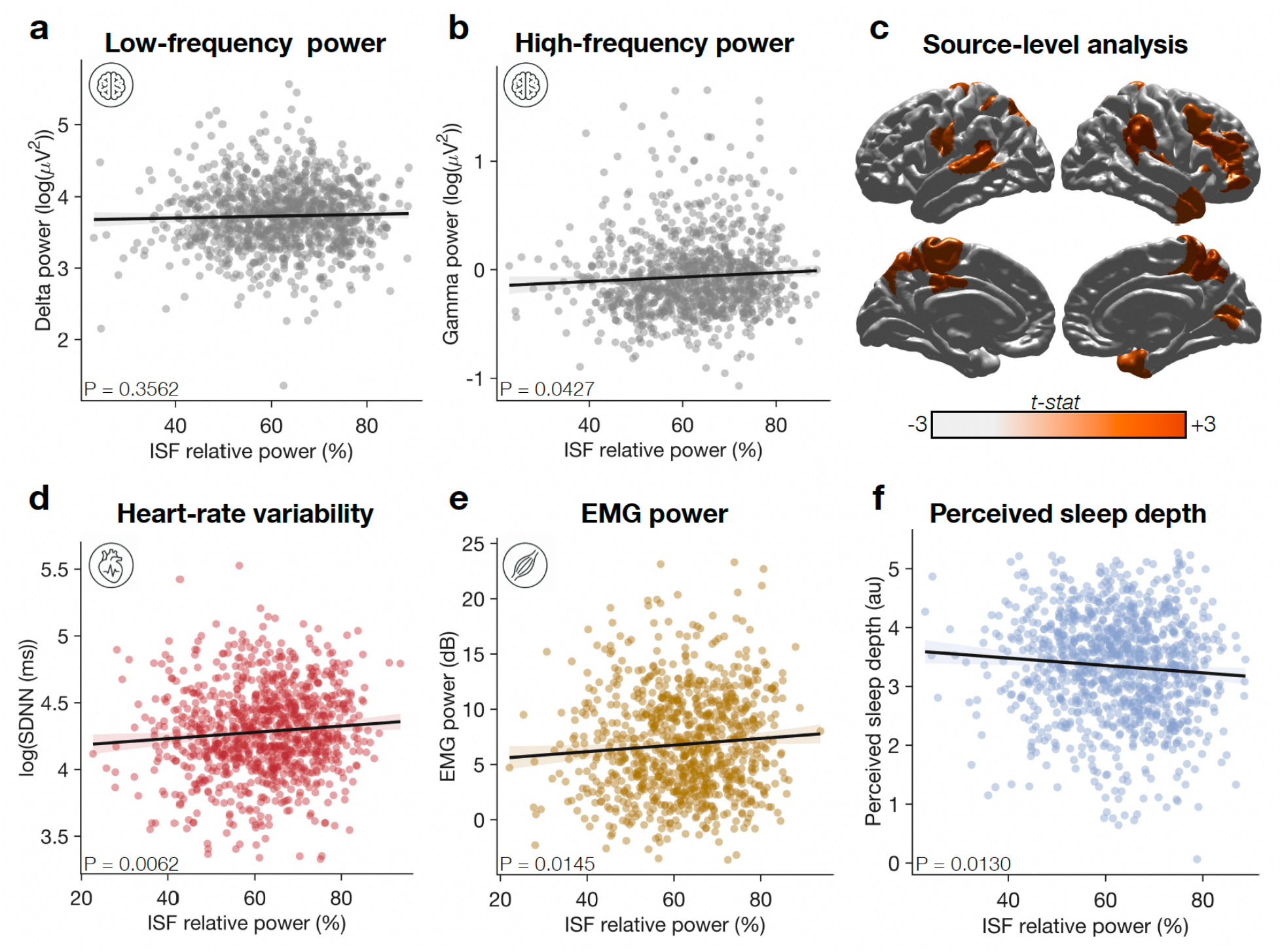
Infraslow spindle dynamics track physiological state and perceived sleep depth. **a,b**, Relationships between ISF relative power and whole-scalp low-frequency (delta, 0.5-4 Hz) (a) and high-frequency (beta-gamma, 20-50 Hz) (b) power, quantified using the median across electrodes. Greater ISF relative power was associated with stronger high-frequency power but not low-frequency power. c, Source-level distribution of the association between ISF relative power and high-frequency cortical activity (200 cortical parcels). Colors indicate t-statistics for parcels showing a significant positive association after one-tailed FDR correction across parcels (P < 0.05). d–f, Relationships between ISF relative power and heart-rate variability (d), indexed by the standard deviation of normal-to-normal intervals (SDNN; log-transformed ms); EMG power (e; dB); and perceived sleep depth (f; Likert scale 1–5). Greater ISF relative power was associated with higher SDNN and EMG power, and with shallower perceived sleep. Points represent individual observations; lines show model-estimated associations and shaded areas indicate 95% confidence intervals. Statistical inference was performed using GLME models including experimental night, time of night and experimental protocol as covariates, with participant as a random intercept. Plotted relationships are adjusted for these covariates and participant-specific random effects.

At the cortical level (Fig. 2a-c), ISF strength was positively associated with median whole-scalp high-frequency power (20–50 Hz; β = 0.0021, 95% CI [0.0001, 0.0041], P = 0.043), but not low-frequency power (0.5–4 Hz; β = 0.0012, 95% CI [−0.0013, 0.0037], P = 0.356). Source-level analyses revealed a spatially distributed association with high-frequency activity, spanning control, salience/ventral-attention, somatomotor, and dorsal-attention networks (FDR corrected P < 0.05, one-tailed). In addition, stronger ISFs were associated with higher heart-rate variability (β = 0.0027, 95% CI [0.0008, 0.0046], P = 0.0062; Fig 2d) and higher EMG power (β = 0.033, 95% CI [0.007, 0.060], P = 0.0145; Fig. 2e).

### Infraslow spindle dynamics predict subjective sleep depth

We then turned to the central question of whether trial-to-trial variations in ISF strength relate to subjective experience. We first focused on perceived sleep depth (Fig. 2f), as previous work showed that greater cortical activation during NREM sleep is associated with shallower subjective sleep ^5,6^. Consistent with this, fluctuations in ISF strength were reflected in subjective experience, with stronger ISFs accompanying reports of shallower sleep (β = −0.0061, 95% CI [−0.0109, −0.0013], P = 0.013).

### Infraslow spindle dynamics distinguish distinct forms of sleep conscious experience

To investigate whether infraslow spindle dynamics are associated with ongoing conscious experience during N2 sleep, awakenings were classified into four experiential categories based on retrospective reports obtained immediately after awakening ^5,9^: *conscious experience* (CE), when participants recalled a subjective experience (432 reports; participant-wise mean ± s.d.: 41.15 ± 21.47%); *conscious experience without recall of content* (CEWR), when participants reported the impression of having experienced something despite being unable to recall its content (364 reports; 35.60 ± 20.12%); *contentless conscious experience with a sense of presence* (CESP; 106 reports; 9.56 ± 9.77%), reflecting a minimal form of phenomenal experience characterized by a subjective sense of being conscious despite the absence of reportable experiential content; and *unconsciousness* (UNC; 122 reports; 13.69 ± 16.18%), when participants reported neither contentful nor contentless conscious experience.

We next examined whether ISF strength differed across these experiential states (Fig. 3a,d-e; Supplementary Fig. S8). CE and CEWR exhibited remarkably similar infraslow dynamics, with no difference in ISF relative power (β = 0.0090, 95% CI [−0.0042, 0.0221], FDR-corrected P = 0.273). By contrast, CESP displayed a distinct physiological profile, characterized by significantly stronger ISFs than CE (β = 0.0267, 95% CI [0.0047, 0.0488], P = 0.039), CEWR (β = 0.0342, 95% CI [0.0129, 0.0555], P = 0.010), and UNC (β = −0.0367, 95% CI [−0.0675, −0.0060], P = 0.039). Neither CE nor CEWR differed significantly from UNC (both P > 0.4).

**Figure 3.**
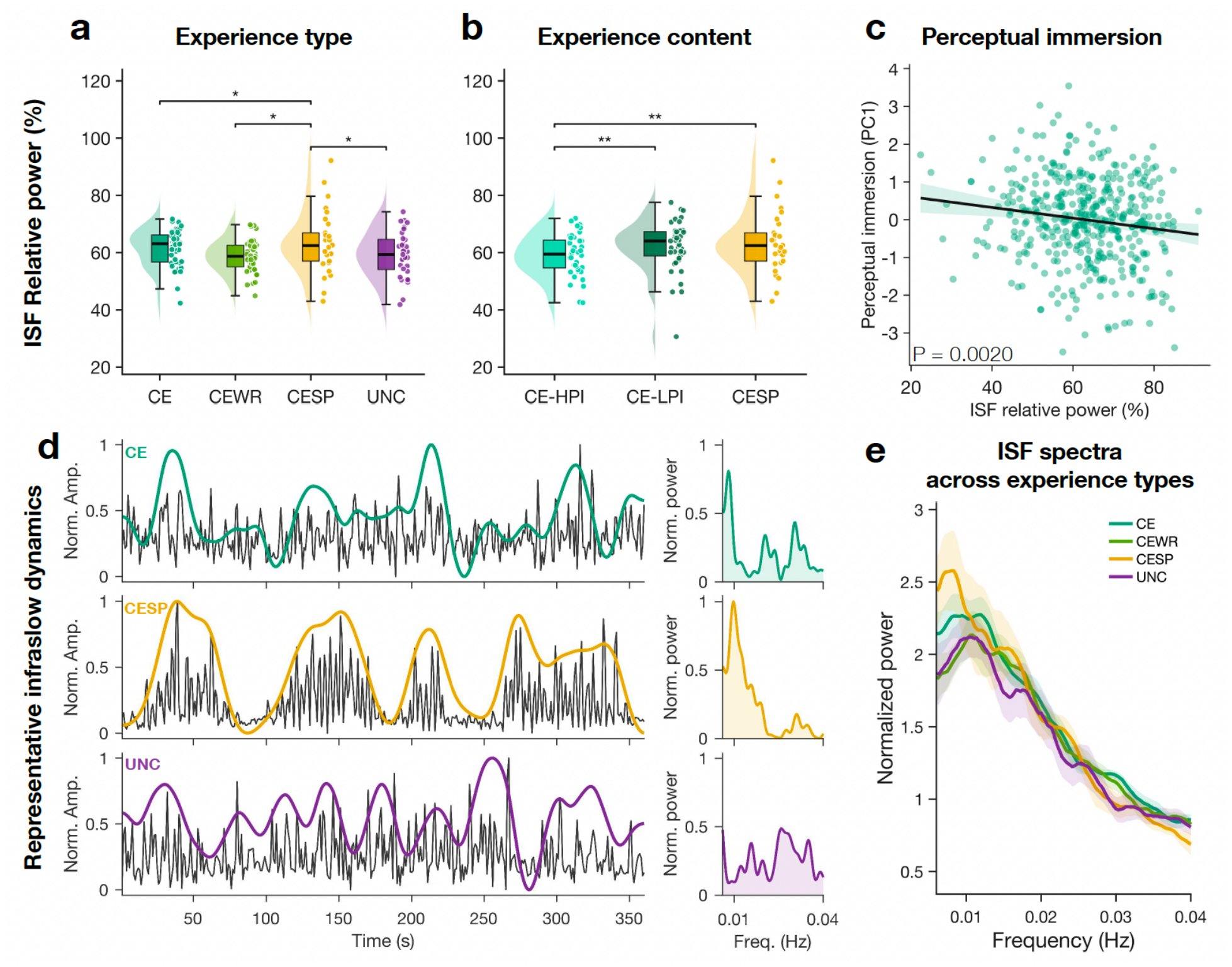
Infraslow spindle dynamics differentiate the quality of subjective experience during NREM sleep. **a**, ISF relative power according to experience type: conscious experience (CE), conscious experience without recall of content (CEWR), contentless conscious experience with a sense of presence (CESP), and unconsciousness (UNC). b, ISF relative power according to experience content. Contentful conscious experiences were divided by a median split of perceptual immersion into high-perceptual-immersion (CE-HPI) and low-perceptual-immersion (CE-LPI) experiences and compared with contentless conscious experiences with a sense of presence (CESP). In a and b, individual points represent participant-level values adjusted for experimental night, time of night, and experiment. Half-violin plots show the kernel-density distribution of participant-level values. Boxes indicate the interquartile range (25th–75th percentiles), horizontal lines indicate the median, and whiskers extend to the most extreme observations within 1.5 times the interquartile range. Asterisks indicate significant pairwise comparisons after FDR correction: * P < 0.05, ** P < 0.01. c, Relationship between ISF relative power and perceptual immersion (PC1). Points represent individual observations; lines show simple linear fits with 95% confidence intervals for visualization. Statistical inference was performed using GLME models including experimental night, time of night, and protocol as covariates and participant as a random intercept. d, Selected representative examples of infraslow spindle dynamics preceding CE, CESP, and UNC reports. Black traces show sigma-band RMS activity and colored traces show the corresponding extracted ISF. Insets show the power spectrum of the ISF for each example. e, Mean normalized ISF power spectra across experience types. Shaded areas indicate bootstrap-estimated SEM (5,000 bootstrap resamples). Spectra were smoothed using a 10-bin moving average.

Overall, these findings indicate that infraslow spindle dynamics do not simply distinguish conscious from unconscious N2 sleep. Instead, the state of contentless awareness (CESP) exhibited a distinct ISF profile relative to both contentful dreams and apparent unconsciousness. This pattern raises the possibility that differences in ISF dynamics are reflected in the qualitative features of conscious experience, rather than in its mere presence or absence.

### Infraslow spindle dynamics track the phenomenology of conscious experience

We therefore asked whether ISF dynamics vary continuously with the phenomenological characteristics of conscious experience. Dream reports differed substantially in their degree of perceptual immersion, ranging from brief, thought-like experiences to prolonged, vivid and multisensory dreams. To capture this variation, we applied principal component analysis (PCA) to five self-rated experiential dimensions: subjective duration, vividness, bizarreness, perceptual versus thought-like quality, and multisensory content (^5^; Supplementary Fig. S9). The first principal component (PC1), explaining 40.9% of the variance, loaded positively on all five dimensions and captured a continuum from brief, thought-like experiences to prolonged, vivid, perceptually rich, and multisensory dreams. We therefore interpreted PC1 as an index of *perceptual immersion*.

ISF strength closely tracked this experiential dimension (Fig. 3c). Greater ISF relative power was associated with lower perceptual immersion (β = −0.0159, 95% CI [−0.0260, −0.0059], P = 0.0020). Thus, infraslow spindle dynamics appeared to scale continuously with the richness and immersive quality of dream experience, with stronger ISFs characterizing shorter, thought-like experiences and weaker ISFs characterizing longer, more perceptual dreams.

### Contentless awareness resembles weakly immersive dreaming

The categorical analyses described above treated dreaming as a single experiential category. However, the PCA revealed substantial variability in perceptual immersion across individual dream reports, and ISF varied continuously along this dimension. This suggested a possible continuity between low-immersion dreaming and CESP, rather than a sharp physiological distinction between the two. We therefore tested whether low-immersion dreams more closely resembled CESP than highly immersive dreams. To this aim, dream reports were stratified into high-immersion (CE-HPI) and low-immersion (CE-LPI) groups using a within-participant median split of perceptual immersion scores (Fig. 3b; Supplementary Figure S10).

As expected from the continuous analyses, highly immersive dreams exhibited weaker ISFs than low-immersion dreams (relative power: β = −0.0307, 95% CI [−0.0485, −0.0129], FDR-corrected P = 0.0022) and CESP (β = −0.0385, 95% CI [−0.0632, −0.0137], P = 0.0036). By contrast, ISF strength did not significantly differ between low-immersion dreams and CESP (β = −0.0102, 95% CI [−0.0354, 0.0149], P = 0.425). These findings indicate that the ISF difference between dreaming and CESP is driven primarily by highly immersive dream experiences.

### Dream immersion accounts for the association between ISFs and perceived sleep depth

The present findings show that ISF dynamics are associated with both perceived sleep depth and the immersiveness of conscious experience, while previous work showed that increasingly immersive dreams are experienced as deeper sleep ^5^. We therefore tested whether the association between ISFs and perceived sleep depth could be statistically accounted for by concurrent changes in dream immersion. Within-subject indirect-effect analyses supported this possibility (Supplementary Table S1). Greater ISF relative power was associated with reduced perceptual immersion, which in turn was associated with shallower perceived sleep, yielding a significant indirect association (ab = −0.0048, bootstrap 95% CI [−0.0085, −0.0013]). After accounting for immersion, there was no evidence of a remaining direct association between ISF relative power and perceived sleep depth (c′ = −0.0036, 95% CI [−0.0130, 0.0054]). Conversely, the alternative pathway, in which perceived sleep depth statistically accounted for the association between ISFs and immersion, was not supported (ab = −0.0037, 95% CI [−0.0086, 0.0003]). The association between ISF relative power and immersion remained significant after accounting for perceived sleep depth (c′ = −0.0139, 95% CI [−0.0228, −0.0027]).

Together, these results indicate that, during N2 dreaming, the relationship between ISFs and perceived sleep depth largely reflects concurrent changes in how perceptually immersive the ongoing experience becomes.

### Posterior slow-wave activity differentiates conscious and unconscious sleep

Despite their strong relationship with perceptual immersion, ISFs did not distinguish dreaming from apparent unconsciousness, suggesting that this distinction depends on other features of N2 physiology. Previous work has linked the presence or absence of conscious experience during NREM sleep to local slow-wave activity within a posterior cortical ‘*hot zone*’ ^3,8^. We therefore quantified posterior slow-wave amplitude as a potential complementary signature of conscious versus unconscious N2 sleep. To isolate spontaneous slow waves, we excluded large-amplitude K-complexes, which are tightly coupled to continuity–fragility cycles and arousal-related processes ^8,14^. In addition, we examined the density of fast (parietal) sleep spindles, as individual spindles constitute the events underlying ISFs but may capture changes in thalamocortical interactions at a shorter timescale. Given the faster dynamics of individual slow waves and spindles relative to ISFs, both analyses focused on the final minute preceding each awakening.

Consistent with their relationship to spindle activity, stronger ISFs measured over the whole 6-min pre-awakening period were associated with greater spindle density during the final minute (β = 0.022, 95% CI [0.008, 0.035], P = 0.0014). Spindle density also showed a pattern across experiential states that partly paralleled that observed for ISFs (Fig. 4a–c; Supplementary Fig. S11). It was lower during CE than during CESP (β = −0.131, 95% CI [−0.227, −0.035], FDR-corrected P = 0.030) and UNC (β = −0.131, 95% CI [−0.233, −0.029], P = 0.030), and lower during CEWR than during CESP (β = −0.115, 95% CI [−0.207, −0.022], P = 0.030). Moreover, across contentful experiences, higher spindle density was associated with lower perceptual immersion (β = −0.065, 95% CI [−0.110, −0.020], P = 0.0048), consistent with the association between stronger ISFs and less immersive dreaming. Importantly, however, spindle density did not significantly differ between CESP and UNC, nor between CE and CEWR or CEWR and UNC (all P > 0.26). Thus, although ISFs were substantially weaker during UNC than CESP, these states showed no significant difference in spindle density shortly before awakening.

**Figure 4.**
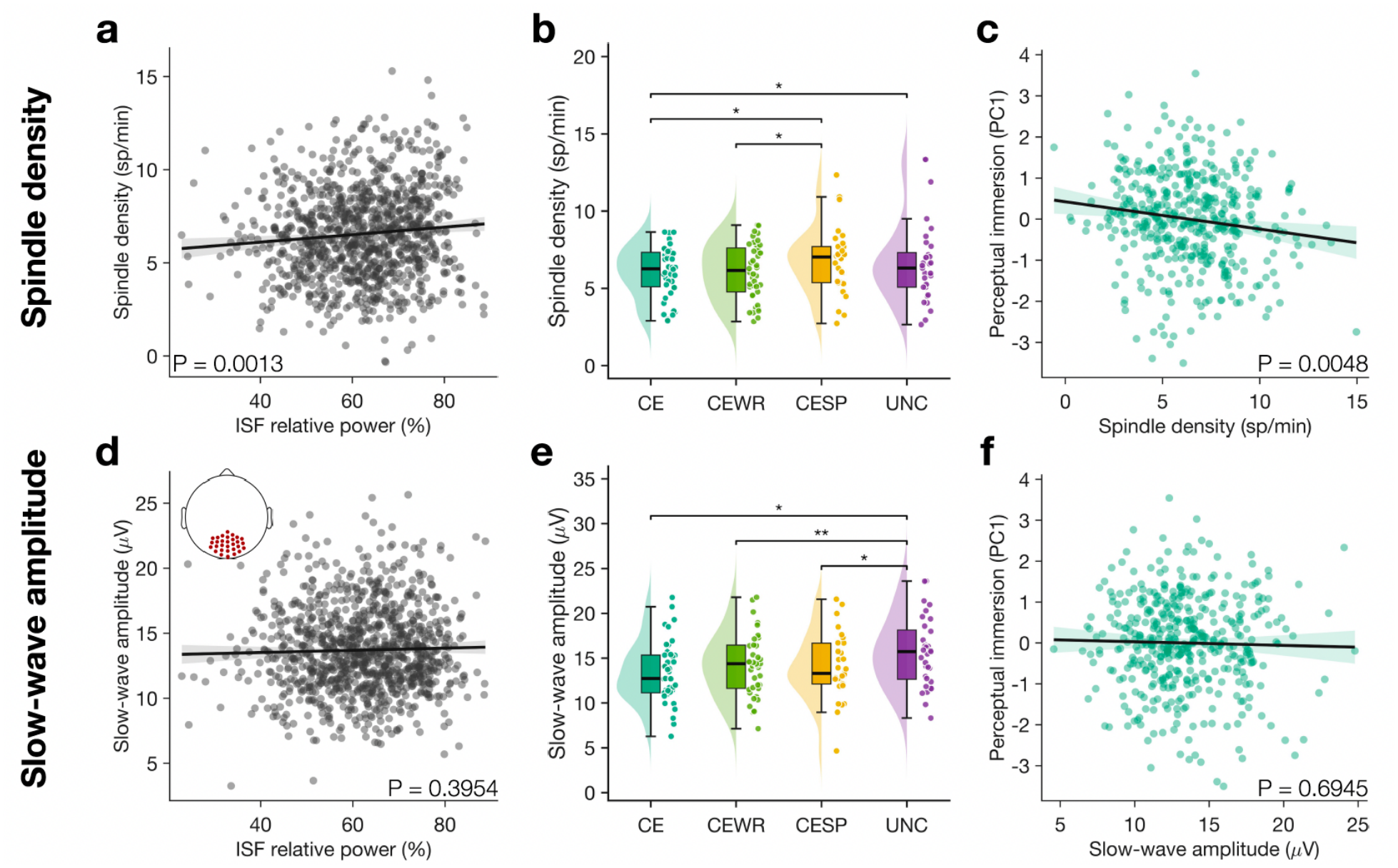
Spindles and slow waves capture distinct dimensions of subjective experience during NREM sleep. **a**, Relationship between ISF relative power and spindle density. b, Spindle density according to experience type: conscious experience (CE), conscious experience without recall of content (CEWR), contentless conscious experience with a sense of presence (CESP), and unconsciousness (UNC). c, Relationship between spindle density and perceptual immersion (PC1) within contentful conscious experiences. d, Relationship between ISF relative power and posterior slow-wave amplitude. The scalp inset indicates the posterior region of interest used to quantify slow-wave amplitude. e, Posterior slow-wave amplitude according to experience type. f, Relationship between posterior slow-wave amplitude and perceptual immersion (PC1) within contentful conscious experiences. In b and e, individual points represent participant-level values adjusted for experimental night, time of night, and experimental protocol. Half-violin plots show the kernel-density distribution of participant-level values; boxes indicate the interquartile range (25th–75th percentiles), horizontal lines indicate the median, and whiskers extend to the most extreme observations within 1.5 times the interquartile range. Asterisks indicate significant pairwise contrasts from GLME models after FDR correction for multiple comparisons: * P < 0.05, ** P < 0.01. In a, c, d, and f, points represent individual observations (adjusted values), and lines show simple linear fits with 95% confidence intervals for visualization. Statistical inference was performed using GLME models including experimental night, time of night, and experimental protocol as covariates and participant as a random intercept.

Posterior slow-wave activity showed a markedly different pattern and was unrelated to ISF strength measured over the preceding 6 min (β = 0.0079, 95% CI [−0.0103, 0.0260], P = 0.3954). Posterior slow-wave amplitude robustly differentiated unconsciousness from conscious states (Fig. 4d–f; Supplementary Fig. S11). Compared with UNC, slow-wave amplitude was lower during CE (β = −0.087, 95% CI [−0.156, −0.019], FDR-corrected P = 0.026), CEWR (β = −0.115, 95% CI [−0.180, −0.050], P = 0.003), and CESP (β = −0.124, 95% CI [−0.218, −0.031], P = 0.026). By contrast, no significant differences emerged among CE, CEWR, and CESP (all FDR-corrected P > 0.26). Consistent with this categorical distinction, posterior slow-wave amplitude was not associated with perceptual immersion among contentful experiences (β = −0.0066, 95% CI [−0.0396, 0.0264], P = 0.694).

## Discussion

We identify infraslow fluctuations in spindle activity (ISF) as a physiological dimension associated with both subjective sleep depth and the organization of conscious experience during NREM sleep. Stronger ISFs characterized a more physiologically activated and subjectively shallower sleep state, but did not simply predict the presence of consciousness. Instead, ISFs were most prominent during poorly immersive conscious experiences and decreased as dream immersion increased, while similarly low levels were also observed during unconsciousness. These phenomenologically distinct low-ISF states were differentiated by slow-wave activity, suggesting that a reduction in ISFs can accompany divergent trajectories toward either immersive conscious experience or unconsciousness. Together, our findings reveal a multidimensional organization of NREM sleep in which distinct cortical dynamics jointly influence the depth and phenomenological structure of the sleeping state.

### Infraslow spindle dynamics track physiological activation and subjective sleep depth

Our findings link infraslow spindle dynamics to physiological activation and the perceived depth of sleep. Stronger ISFs were associated with increased high-frequency cortical activity, heart-rate variability, and muscular activity, consistent with a more activated physiological state. Previous studies have shown that infraslow spindle fluctuations track oscillations in noradrenergic activity, particularly those arising from the locus coeruleus, and organize alternating periods of sleep stability and fragility, with arousal-related cortical and autonomic events occurring preferentially at specific phases of the ISF cycle ^12–18^. The present study extends these previously described temporal relationships by showing that variations in the overall strength of ISFs are associated with corresponding changes in cortical and peripheral arousal-related activity. Thus, beyond organizing the timing of arousal-related events, infraslow spindle dynamics also track the overall level of physiological activation across individual N2 periods.

Importantly, these physiological fluctuations were also reflected in how deeply participants experienced themselves to be asleep. Subjective sleep depth has traditionally been assumed to increase across progressively ‘deeper’ NREM sub-stages (N1-N3), whose distinction is itself largely based on the occurrence and prevalence of slow waves ^19^. Recent studies, however, challenged a direct correspondence between slow-wave activity and perceived sleep depth ^5,6^. Our results indicate that the strength of ISFs, reflecting ongoing arousal-related dynamics, may represent a more informative physiological correlate of perceived sleep depth during NREM sleep.

### Infraslow spindle dynamics differentiate the quality of conscious experience

While ISF strength showed a linear relationship with perceived sleep depth, its association with conscious experience was more complex. ISFs were most prominent during contentless conscious states characterized by a mere sense of presence, compared with both contentful conscious experiences (including experiences for which specific content could not be recalled) and unconsciousness. Among contentful experiences, ISFs further showed a graded relationship with dream phenomenology: highly immersive perceptual experiences emerged when ISF activity was lowest, whereas simpler, less immersive experiences were associated with progressively stronger ISFs, approaching the levels observed during contentless consciousness. Thus, rather than simply distinguishing consciousness from unconsciousness, ISFs may reflect physiological conditions that either permit or constrain the emergence of rich and immersive perceptual experiences during sleep.

These findings are consistent with previous work indicating that perceived sleep depth is related to the form taken by ongoing subjective experience, being lowest during contentless conscious states and increasing toward both immersive dreaming and unconsciousness ^5^. The present results suggest that ISFs may provide a physiological basis for this relationship. Indeed, when conscious experience was present, weaker ISFs were associated with deeper perceived sleep primarily to the extent that they accompanied more immersive dreaming.

Importantly, this pattern argues against the idea that richer dreaming simply reflects a more activated or aroused brain state ^20^. Instead, the emergence of immersive dreaming was associated with a reduction in ISFs, suggesting that arousal-related, noradrenergic dynamics ^13,14^, may need to be attenuated for subjective experience to develop into a coherent, perceptually immersive world (i.e., a full-fledged dream). Interestingly, this is consistent with the notion that REM sleep, characterized by markedly reduced noradrenergic activity, is associated with a greater prevalence of vivid, immersive dreaming relative to NREM ^4,21^. Yet low ISFs during N2 sleep also characterized unconsciousness, indicating that their attenuation may be permissive rather than sufficient for immersive conscious experience. ISFs may therefore index the physiological conditions that constrain experiential immersion, whereas whether consciousness is present at all may depend on additional physiological processes.

### Complementary oscillatory dynamics organize distinct forms of conscious experience

Previous work points to posterior cortical slow-wave activity as a potential physiological determinant of this distinction. Indeed, reduced low-frequency activity over posterior regions has been associated with conscious experience during both NREM and REM sleep ^8–10^. This finding has been interpreted as evidence that reduced cortical bistability within a posterior cortical ‘*hot zone*’ may represent a common condition for consciousness across sleep stages ^3^. Consistent with this view, we found that posterior slow-wave amplitude was reduced during all conscious states relative to unconsciousness, irrespective of their phenomenological content or degree of immersion. Thus, while ISF differentiated the quality of conscious experience, posterior slow-wave activity primarily reflected its presence or absence.

Notably, similarly weak ISFs accompanied both immersive dreaming and unconsciousness, but within distinct oscillatory contexts. Immersive dreaming was characterized by both weaker ISFs and reduced spindle density, together with reduced posterior slow-wave amplitude, consistent with a relative shift towards a more REM-like pattern ^13,22,23^. During unconsciousness, by contrast, weak ISFs coexisted with relatively preserved spindle density and stronger posterior slow waves, resembling aspects of physiologically deeper (N3) NREM sleep ^12,24,25^. These observations suggest that reduced ISFs may accompany divergent physiological configurations, extending toward either REM-like or N3-like states.

A possible explanation for these distinct configurations involves the interplay of neuromodulatory systems. If ISFs primarily reflect noradrenergic dynamics, their attenuation may accompany reduced noradrenergic influence in both immersive dreaming and unconsciousness, while the activity of other neuromodulatory systems contributes to their differentiation ^26–29^. Acetylcholine represents a plausible candidate, as increased cholinergic activity promotes thalamocortical activation and suppresses slow waves and spindles ^30–33^. Thus, reduced ISFs accompanied by greater cholinergic influence might favor a more REM-like configuration supporting immersive dreaming, whereas reduced activity across arousal-promoting systems might favor synchronized, slow-wave-rich activity and unconsciousness. Although speculative, this interpretation suggests that N2 sleep may encompass transient configurations extending toward both REM-like and N3-like states without corresponding transitions in conventional sleep staging.

More broadly, these observations suggest that N2 sleep may represent a dynamic crossroads between competing physiological configurations. Continuous fluctuations in the balance among neuromodulatory systems could move the brain between a relatively activated, arousal-prone N2 configuration and states increasingly resembling either REM or slow-wave-rich N3 sleep ^34–36^, with corresponding changes in conscious experience. Conventional sleep stages may represent relatively stable attractor states within this multidimensional landscape, whereas the substantial physiological and phenomenological variability observed within stages may reflect ongoing movement between them. From this perspective, infraslow neuromodulatory dynamics provide a temporal scaffold upon which other state-dependent processes act to organize not only sleep physiology, but also the presence and form of the experiences that accompany it.

### Limitations

While previous work has closely linked ISF to infraslow oscillations in locus coeruleus activity ^13^, we did not directly measure noradrenergic activity. The neuromodulatory mechanisms proposed here therefore remain to be established. Combining serial awakenings with pharmacological manipulations or direct or imaging-based measures of locus coeruleus activity will be important to determine how changes in noradrenergic signaling contribute to the ISF dynamics associated with different forms of conscious experience. This question may also have clinical relevance. Pharmacological treatments affecting noradrenergic signaling have been shown to alter sleep spindle activity and dream recall ^37–39^, raising the possibility that changes in infraslow spindle organization contribute to their effects on subjective sleep experience. Moreover, altered noradrenergic activity and changes in sleep experience have both been reported in insomnia ^6,40–42^, suggesting that disrupted ISF dynamics may contribute to the characteristic mismatch between physiological and subjective sleep in this disorder.

### Conclusion

Our findings challenge the traditional view of sleep as a succession of discrete physiological states and consciousness as varying along a single dimension of arousal. Instead, they suggest that sleep encompasses a dynamic landscape of physiological configurations, each associated with distinct forms of subjective experience. By linking infraslow arousal-related dynamics to variations in sleep perception and consciousness, our study provides a framework for understanding how ongoing brain activity shapes the subjective experience of sleep beyond conventional sleep-stage boundaries.

## Materials and Methods

### Participants

The present study included data collected across two experimental protocols employing overnight high-density EEG recordings and a serial awakening paradigm targeting N2 sleep ^5^. The protocols shared the same participant selection criteria, sleep recording procedures, and awakening paradigm, but differed in experimental manipulations not directly relevant to the present analyses (see below).

Healthy volunteers aged 18–40 years were recruited via advertisements and word of mouth. Participants were required to maintain regular sleep schedules (6–9 h per night) and to report good sleep quality (*Pittsburgh Sleep Quality Index* score ≤ 8; ^43^). Exclusion criteria included: extreme chronotype (*Morningness–Eveningness Questionnaire* score > 70 or < 30; ^44^); excessive daytime sleepiness (*Epworth Sleepiness Scale* score > 14; ^45^); clinically relevant anxiety (*Beck Anxiety Inventory* score > 18; ^46^) or depressive symptoms (*Beck Depression Inventory* score > 14; ^47^); use of medications affecting sleep, cognition, or brain function; current or past diagnosis of sleep, neurological, psychiatric, or neurodegenerative disorders; history of substance abuse within the past six months; pregnancy or breastfeeding; and contraindications to MRI (e.g., metallic implants, pacemaker). The study was conducted in accordance with the *Declaration of Helsinki* and approved by the *Joint Ethical Committee of the Scuola Superiore Sant’Anna and the Scuola Normale Superiore* (resolutions 21/2020 and 22/2020). All participants provided written informed consent and received monetary compensation.

For protocol #1, 29 volunteers were screened; one did not meet inclusion criteria, and two withdrew prior to participation. Of the remaining participants, two were excluded after the first night due to inability to initiate sleep during the experimental protocol. For protocol #2, 33 volunteers were screened; four were excluded based on inclusion criteria. Among those enrolled, four participants were excluded (three after two nights and one after one night) due to difficulty falling asleep during the experimental sessions. Five participants took part in both protocols.

### Experimental procedure

Participants completed four non-consecutive overnight sessions ^5^. In protocol #1, each session was preceded by a 2-h pre-sleep task. On three nights, participants performed a sensory duration discrimination task in a single modality (visual, auditory, or tactile; one modality per night), whereas on the fourth night they completed a set of shorter tasks engaging all three sensory modalities. All four conditions were presented in counterbalanced order across participants. In protocol #2, single, brief sensory stimulations (visual, auditory, or vibrotactile) were delivered during consolidated N2 sleep. Awakenings were triggered shortly after stimulus-evoked K-complexes (large-amplitude slow waves with a peak frequency of ∼1 Hz). Sham awakenings, not preceded by stimulation, were also performed. The present analyses include all awakenings from protocol #1 and sham awakenings from protocol #2.

At screening, participants completed additional questionnaires and cognitive assessments (including handedness, imagery, dreaming attitudes, anxiety, and memory tests; ^5^). Eligible participants were familiarized with the experimental procedures and trained on the dream report questionnaire administered after each awakening ^9^. They were also instructed to wear an actigraph (MotionWatch 8, *CamNtech*) on the non-dominant wrist throughout the study to monitor sleep–wake patterns. Actigraphy was reviewed prior to each session to ensure that participants had regular bed and rise patterns, and adequate sleep in the days leading up to the experiment.

Overnight recordings were acquired using high-density EEG (256 channels; *eego™mylab* system with *waveguard™original* caps, *AntNeuro*) at a sampling rate of 500 Hz. Signals were referenced online to electrode Z12Z (posterior to Cz in the 10–20 system). Electrode impedance was maintained below 20 kΩ, and electrode positions were digitized prior to recording (*xensor™*, *AntNeuro*). Standard polysomnography additionally included electrooculography (EOG), submental electromyography (EMG), electrocardiography (ECG), and respiratory monitoring. Sleep staging was performed online according to *American Academy of Sleep Medicine* (AASM) criteria ^19^.

The awakening criteria and procedures were identical across experimental protocols. Awakenings were induced using a 1.5 s computerized alarm sound after at least 15 minutes from sleep onset and 5 minutes of stable N2 sleep. Awakenings in other sleep stages were avoided to minimize possible alterations to sleep structure and sleep-related processes. To minimize possible cross-stage contaminations and memory carry-overs, awakenings within 10 minutes from the end of a REM sleep period were also avoided. Up to four awakenings per sleep cycle were performed, with a target of 8–12 awakenings per night. Experimental sessions ended at approximately 07:00 AM. Only participants who completed all four nights were included in the analyses.

### Dream questionnaire

Upon each awakening, participants completed a structured questionnaire assessing their immediate pre-awakening experience. The questionnaire was administered via a custom MATLAB script (*Psychtoolbox-3*; ^48^) and delivered through pre-recorded audio prompts. To ensure consistent understanding, participants were trained during the screening session using a standardized instruction manual ^5^, practiced the questionnaire at home for one week, and received a final review before the first experimental night.

Participants first provided a free verbal report describing “*what was going through their mind*” immediately prior to awakening. Based on these reports, experiences were classified into three primary categories ^9^: *conscious experience* (CE), if any content (e.g., perceptual, cognitive, or emotional) was reported; *conscious experience without recall of content* (CEWR), if participants reported having experienced something but could not recall specific content (so-called “*white dreams*”); and *no conscious experience* (NCE), if no subjective experience was reported. Follow-up questions further refined this classification ^5^. CE reports were accompanied by an estimate of subjective duration in minutes. CEWR reports were subdivided into those with an impression of having forgotten a rich, complex experience (*rich* (r)CEWR) and those without such an impression (*simple* (s)CEWR). These sub-categories were not analyzed in the present work. For NCE reports, participants were asked whether they experienced a minimal, contentless form of awareness, such as a sense of being alive or of the present moment and passage of time, despite the absence of specific reportable mental content. Reports affirming this were classified as *contentless conscious experience with a sense of presence* (CESP), whereas those reporting no such impression were classified as *unconscious* (UNC). Offline evaluation by trained raters confirmed first-level classifications, with only 0.9% of CE and 0.8% of CEWR reports requiring reclassification and consequent removal of their second-level labels.

Then, all participants reported perceived sleep depth prior to awakening and their level of sleepiness upon awakening using 5-point Likert scales. For CE reports, additional Likert scales captured phenomenological features, including vividness, perceptual versus thought-like quality, bizarreness, emotional valence and intensity, degree of relation to waking experiences, insight (awareness of dreaming), and volitional control. Participants also indicated the presence (yes/no) of sensory modalities (visual, auditory, tactile, olfactory, gustatory) and their confidence in the report.

To obtain a low-dimensional characterization of conscious experiences, we applied principal component analysis (PCA) to a set of phenomenological features, building on an approach previously used to identify a dimension of dream immersiveness ^5^. Here, the feature set was adapted to more directly capture the perceptual and sensory richness of experience and included log-transformed duration, vividness, bizarreness, perceptual versus thought-like quality, and multimodal sensory content, quantified as the number of sensory modalities reported (range, 0–5; visual, auditory, tactile, gustatory, and olfactory).

### MRI data acquisition

All participants underwent an MRI session that included the acquisition of high-resolution anatomical images using a magnetization-prepared rapid gradient echo (MPRAGE) sequence (TR = 7 ms, TE = 3.2 ms, flip angle = 9°, field of view = 180 mm, acquisition matrix = 224 × 224, voxel size = 1 × 1 × 1 mm³, 180 sagittal slices). Scans were acquired on a Philips 3T Ingenia system equipped with a 32-channel phased-array head coil.

### EEG data preprocessing

Continuous recordings were segmented into 362-s epochs ending 2 s after alarm onset. Each segment was visually inspected offline to confirm that awakenings occurred from N2 sleep according to AASM criteria ^19^. Sleep stage verification was based on a reduced montage (F3, C3, P3, O1 referenced to the right mastoid), together with bipolar EOG and EMG signals. EEG data were band-pass filtered (0.3–35 Hz), and EMG signals were filtered between 10 and 100 Hz. Only segments confirmed as originating from N2 sleep were retained for further analysis.

Preprocessing was performed using a semi-automated pipeline implemented in MATLAB (*The MathWorks*) and based on EEGLAB (v2021.0). Line noise was attenuated using *ZapLine-plus* ^49,50^, and noisy channels were identified using the PREP pipeline’s *findNoisyChannels* wrapper function ^51^. Artifact correction was performed using independent component analysis (ICA; ^52^). To optimize decomposition, data from all retained epochs within each night were first copied, band-pass filtered (0.5–45 Hz), and concatenated. Previously identified bad channels were excluded from ICA, and dimensionality was reduced to 150 components using PCA prior to decomposition.

Independent components were classified using ICLabel (^53^; class labels: ‘*brain’*, ‘*muscle’*, ‘*eye’*, ‘*heart’*, ‘*line noise*’, ‘*channel noise*’, ‘*other*’). Components were retained if the probability of a ‘*brain*’ classification exceeded 0.25 or, when ‘*brain*’ was the second most probable class, if the ratio between brain and the highest-probability non-brain class exceeded 0.8. Component classifications were subsequently reviewed by expert raters and adjusted where necessary. The resulting ICA weights and transformation matrices were then applied to the original unfiltered data, from which artifactual components were removed. Finally, previously excluded channels were reconstructed using spherical spline interpolation.

### Sleep spindle detection

Sleep spindles were detected using an adaptation of the *individual adjustment method* (IAM) for high-density EEG ^54^ (Supplementary Figure S1). A surface Laplacian *current-source-density* (CSD) transformation was applied to the 256-channel EEG using spherical splines (FieldTrip *ft_scalpcurrentdensity*; regularization parameter λ = 1 × 10^-^³)). Channel-wise amplitude spectra for the 6 min preceding each awakening were obtained from linearly detrended, Hann-tapered 4-s windows with 75% overlap and averaged across windows using a 15% trimmed mean.

To constrain sigma sub-band identification, two 50-channel regions of interest (ROIs) were defined from amplitude spectra averaged across all participants by selecting the 50 channels showing the strongest spectral amplitude in the slow (<13 Hz; frontal ROI) and fast (>13 Hz; parietal ROI) spindle ranges, respectively. The channel-wise amplitude spectrum associated with each awakening was smoothed using a Savitzky–Golay filter with a second-order polynomial and a five-bin window (equivalent to a 1.25 Hz-wise window). The second derivative profile of the amplitude spectrum (D2) was then calculated and sign-inverted, such that concave spectral peaks appeared as positive deflections. Within each ROI, the five channels showing the largest integrated positive deflection within the 9–16 Hz range were averaged to obtain a robust sigma-peak profile for each pre-awakening period. Candidate peak intervals within the 9–16 Hz range were delimited by successive D2 zero crossings, corresponding to inflection points in the amplitude spectrum. Only intervals of at least 0.5 Hz were retained. For each identified peak interval, all EEG channels were filtered using a frequency-domain Gaussian filter centred on the corresponding spectral maximum, with the full-width at half maximum (FWHM) defined by the distance between the peak’s two inflection points and capped at 1 Hz. Channel-specific IAM thresholds were calculated from the amplitude spectrum as the mean amplitude at the two filter boundaries multiplied by the number of frequency bins spanned by the filter ^54^. The amplitude envelope was obtained by rectifying the filtered signal, smoothing it with an 88-ms Hann window and scaling it by π/2. Events in which the amplitude envelope exceeded the corresponding threshold for 0.5–2.5 s were retained as detected spindles.

Finally, for each detected spindle, the corresponding EEG segment was extracted, and its power spectral density (PSD) was estimated after linear detrending, Hann tapering, and zero-padding to 20 s. Spindle peak frequency was defined as the frequency of the largest local maximum in the event PSD within the corresponding spindle-frequency range.

### Classification of fast and slow spindles

To distinguish slow and fast spindles subtypes, we implemented a method based on *Shared Component Analysis* (SCA; ^55^). SCA prioritizes components that are consistently expressed across multiple sensors, based on the assumption that spatially shared activity is more likely to reflect physiologically relevant sources than sensor-specific variance. We extended this principle from the temporal to the spectral domain by applying SCA to amplitude spectra (Supplementary Fig. S2-S3). Each component was represented by a spectral profile and a corresponding scalp projection. A zero crossing in the spectral profile marked the frequency at which the associated topography reversed polarity, thereby providing a data-driven boundary between adjacent frequency ranges, without imposing a fixed frequency cut-off. Two methodological considerations guided the implementation of this approach. First, SCA ranks components according to how strongly they are shared across sensors rather than their physiological identity. Each decomposition therefore produced multiple candidate components, and the alpha-to-slow or slow-to-fast transition was not necessarily represented by a fixed component rank. Second, the frequency interval supplied to SCA had to be constrained to contain the transition of interest without mixing adjacent spectral regimes. To identify the relevant components, group-level spatial templates were generated by applying SCA separately to spectra averaged across all recordings within 8–11 Hz and 10–16 Hz. The components showing the clearest alpha-to-slow and slow-to-fast topographic transitions were selected by visual inspection, and their scalp projections were retained as templates. The spectral intervals used for participant-level SCA were then calibrated to each participant’s spindle-frequency distribution using the median peak frequencies of detected spindles, thereby accounting for the interindividual variability in spindle frequency. Within each participant, events were pooled across awakenings according to whether their detection channel belonged to the frontal or parietal ROI defined during spindle detection. Spindle peak frequencies between 9 and 13.5 Hz from frontal channels and those above 11.5 Hz from parietal channels were retained, and the median of each distribution provided the participant-specific slow– and fast-sigma reference frequencies. These values served only to delimit the SCA search intervals.

Channel-wise amplitude spectra were averaged across awakenings using a 20% trimmed mean and interpolated to 0.05-Hz resolution. SCA was then applied separately between 8 Hz and the slow-sigma reference to identify the alpha/slow transition and between the slow– and fast-sigma references to identify the slow/fast transition. Three components were extracted within each interval. The first component typically resembled the mean spectral profile across channels and predominantly captured the broad, aperiodic structure of the spectrum, whereas subsequent components emphasized spatially varying oscillatory features and the transitions between them. Among these components, the one whose scalp projection showed the highest absolute spatial correlation with the corresponding group-level template was retained. The zero crossings of the selected components then defined the participant-specific alpha/slow and slow/fast boundaries. Spindles with peak frequencies between the alpha/slow and slow/fast boundaries were classified as slow, whereas those between the slow/fast boundary and the upper limit of 16 Hz were classified as fast. In addition to providing participant-specific spectral boundaries, the selected shared components captured the characteristic spatial organization of slow– and fast-sigma activity across the scalp. We therefore used their scalp projections to derive participant-specific regions of interest (ROIs) for each sigma sub-band. For each participant, channels were ranked according to their weights in the selected SCA scalp projection, and the 50 channels at each extreme of the distribution were used to define the slow– and fast-sigma ROIs, respectively. This allowed subsequent analyses to account for individual variability not only in spindle frequency but also in the scalp distribution of spindle activity.

### Quantification of infraslow sigma fluctuations

Infraslow sigma fluctuations (ISFs) were quantified from the temporal variations of sigma-band amplitude during the 6-min interval preceding each awakening (Supplementary Fig. S4-S5). Since spindle frequency varies across individuals and over the course of sleep ^22,54^, the center frequency of sigma activity was determined from the detected spindle events in each pre-awakening period. In particular, spindle PSDs were averaged across the participant-specific ROI previously identified using the SCA procedure, separately for slow and fast spindles, and the local maximum of the resulting spectrum was taken as the trial-specific sigma frequency. The continuous EEG was then filtered around each trial-specific sigma frequency using a Gaussian band-pass filter with a FWHM of 0.75 Hz. Following filtering, signals were transformed to CSD using surface Laplacian (see above). The temporal modulation of sigma activity was estimated from the root-mean-square (RMS) amplitude of the filtered signal, computed using a 50-ms sliding window. Within the corresponding ROI, the channel exhibiting the highest mean sigma RMS amplitude over the 6-min pre-awakening period was selected for subsequent ISF analysis. This yielded a continuous trial-specific sigma-amplitude envelope, which was subsequently downsampled to 1 Hz and subjected to first-order robust detrending (NoiseTools *nt_detrend;* ^56^) to improve stationarity prior to spectral estimation. The PSD of the resulting time series was then estimated using the multitaper method (time–bandwidth product, NW = 1.25), with zero-padding to 3600 samples to obtain a finely sampled frequency axis. Spectral analyses were restricted to the 0.006–0.06 Hz infraslow range, corresponding to fluctuation periods of approximately 17–167 s. Within this interval, two complementary metrics were used to characterize the spectral profile of sigma modulation. As ISF spectra often showed broad or weakly defined peaks, their characteristic frequency was primarily summarized by the spectral centroid rather than by the frequency of the maximum spectral peak alone. The ISF spectral centroid was calculated as the power-weighted mean frequency between 0.006 and 0.06 Hz, providing a continuous estimate of the characteristic timescale of sigma fluctuations. Peak frequency was nevertheless retained as a descriptive measure. In addition, ISF relative power was calculated as the integrated power between 0.006 and 0.03 Hz divided by the total power between 0.006 and 0.06 Hz, thereby indexing the relative contribution of the typical ISF frequency peak (< 0.03 Hz) relative to the broader infraslow range ^12^. For phase-based analyses, the fast-sigma RMS time series was band-pass filtered between 0.006 and 0.03 Hz using a second-order Butterworth filter applied forward and backward to obtain a zero-phase response. The instantaneous phase of the resulting infraslow signal was derived from its analytic representation using the Hilbert transform and expressed between 0 and 2π radians, with 0 corresponding to the positive peak and π to the trough of the ISF cycle. This phase time series was subsequently used to characterize the timing of discrete physiological events relative to the infraslow sigma cycle.

### Relationship between ISF phase and transient physiological events

Given prior evidence that transient arousal-related physiological events preferentially occur at specific phases of the ISF cycle, K-complexes, heart-rate surges, and transient EMG activations were detected within each 6-min pre-awakening segment to determine whether a similar temporal organization was present in our data ^14,15^.

Potential K-complexes were detected using a PCA-based multichannel approach. PCA was applied to the EEG signal filtered between 0.5 and 2 Hz, and, among the first two components, the one showing the strongest absolute spatial correlation with a frontal *delta*-power reference topography was retained. The corresponding component time series was z-scored, and candidate events were defined as contiguous time-points with z-value below −3. Because the standardized component time series is dimensionless, the spatial weights of the selected component were subsequently applied to the broadband EEG signal (0.25–45 Hz) to recover the corresponding waveform in voltage units. For each candidate event, the most negative broadband peak was identified, and only events reaching a negative amplitude below −75 µV were retained as putative K-complexes.

Heart rate surges were derived from ECG activity. ECG signals were band-pass filtered between 0.5 and 35 Hz, and R-peaks were identified using the HEPLAB fast detection algorithm ^57^. Detected R peaks were subsequently corrected for missed, extra, or misaligned beat detections using the fixpeaks function from the HRV Artifact Correction toolbox ^58^. R–R intervals were then calculated between consecutive corrected R peaks and assigned to the temporal midpoint between each pair of beats. The resulting irregularly sampled R–R series was spline-interpolated onto the original 500-Hz time axis and converted to instantaneous heart rate as 60 divided by the R–R interval. The heart-rate time series was smoothed using a 5-s moving average, first-order detrended, and z-scored within each trial. Heart-rate surges were then identified using a dual-threshold procedure. The lower threshold (z > 0.75) was used to identify the onset and offset of each event, defined as the beginning and end of a contiguous period above this threshold. To ensure that these periods represented robust heart-rate increases rather than smaller fluctuations around the threshold, an event was retained only if the heart-rate signal also reached an upper threshold of z > 1.5. Finally, only events lasting between 5 and 30 s were included.

Transient muscular activations were detected from the EMG signal. The time-series was band-pass filtered between 20 and 200 Hz, and its amplitude envelope was estimated as the RMS using a 1-s moving window. The resulting signal was linearly detrended and z-scored. EMG activations were identified using a dual-threshold procedure similar to the one applied for heart rate surges: event boundaries were defined by contiguous periods in which the z-scored RMS envelope exceeded 0.5, and candidate events were retained only if they reached a z-score of 3 and lasted between 1 and 15 s.

For phase-coupling analyses, the instantaneous fast-sigma ISF phase was sampled at the temporal reference point of each detected physiological event: the negative peak for K-complexes and the onset of heart-rate surges and EMG activations. Event phases were pooled across trials, and departure from a uniform circular distribution was assessed using the Rayleigh test implemented in the CircStat toolbox. The preferred ISF phase for each event type was estimated as the circular mean of the corresponding phase distribution.

### Peripheral physiological activity across the pre-awakening period

In addition to the detection of transient physiological events described above, summary measures of cardiac and muscular activity were computed across each 6-min pre-awakening period. These measures were used to examine whether trial-to-trial variations in ISF were associated with corresponding variations in peripheral physiological activity. Using the cardiac preprocessing procedures described above, heart-rate variability was quantified as the standard deviation of the normal-to-normal R-R intervals (SDNN), calculated across the entire pre-awakening period and log-transformed before statistical analysis. EMG power was estimated across the same period using Welch’s method with 2-s Hann-tapered windows and 75% overlap. The resulting PSD was integrated between 10 and 200 Hz and expressed in decibels (dB).

### EEG-power scalp-level analysis

EEG power was quantified over the full 6-min pre-awakening period in the *delta* (0.5–4 Hz) and *beta-gamma* (20–50 Hz) frequency bands. For each channel, power spectral density (PSD) was estimated using Welch’s method (MATLAB *pwelch* function) with 4-s Hamming windows and 90% overlap. Band-specific power was calculated by integrating the PSD over the corresponding frequency range using the trapezoidal method and was log-transformed before statistical analysis. To assess overall scalp activity while limiting the influence of channels with extreme power values, whole-scalp *delta* and *beta-gamma* power were quantified as the median band-specific power across electrodes.

### EEG-power source-level analysis

Source reconstruction was performed in MNE-Python (v1.12.1) using participant-specific structural MRI data processed with FreeSurfer (v7.4.1). Before source estimation, EEG signals were linearly detrended, downsampled to 250 Hz, band-pass filtered between 0.3 and 80 Hz using a zero-phase finite impulse response filter, and converted to an average reference. Individual T1-weighted images were processed using the FreeSurfer *recon-all* pipeline to reconstruct the cortical surfaces and tissue boundaries. Digitized electrode positions were coregistered to each participant’s MRI using the scalp surface as the anatomical reference. Forward models were computed using a three-layer boundary element model (BEM), with conductivities of 0.3, 0.006, and 0.3 S/m for the scalp, skull, and brain, respectively, and a cortical source space with approximately 6-mm spacing between dipoles. EEG covariance was estimated using the OAS (Oracle Approximating Shrinkage) method implemented in MNE-Python from the −65 to −5 s pre-awakening interval. A single covariance matrix was estimated across all epochs within each experimental night for each subject, and used for whitening and rank estimation. Source activity was reconstructed using exact low-resolution electromagnetic tomography (eLORETA), with dipole orientations constrained to be predominantly normal to the cortical surface (loose orientation constraint = 0.2; SNR = 3).

Regional source time series were extracted according to the Schaefer 2018 cortical atlas (200 parcels, ^59^). Atlas labels were projected from template space onto each participant’s cortical surface using FreeSurfer’s *mri_surf2surf*. For each parcel, a representative time series was obtained by averaging source estimates across dipoles after correcting for orientation sign ambiguity using a sign-flip procedure based on local surface normals. For each cortical parcel, PSD was estimated over the 6-min pre-awakening period using Welch’s method with 4-s Hann-tapered windows and 99% overlap. Low-frequency (*delta*) and high-frequency (*beta-gamma*) power were calculated by integrating the PSD within the 0.5–4 Hz and 20–50 Hz ranges, respectively.

### Pre-awakening slow-wave and spindle activity

Slow-wave amplitude and fast-spindle density were quantified during the final 60 s before each awakening to characterize sleep activity on a shorter timescale than the 6-min ISF analyses. These measures were selected to capture complementary aspects of NREM activity not directly reflected by ISF. Specifically, whereas ISF primarily reflects the temporal organization of spindle activity into infraslow fluctuations, spindle density quantifies the overall occurrence of discrete spindle events ^60^. For slow waves, we focused on amplitude based on previous evidence that local slow-wave amplitude is more strongly associated with the presence or absence of conscious experience during NREM sleep than slow-wave density ^8^.

Slow waves were detected independently at each EEG channel using an approach adapted from previous work ^61^. EEG signals were re-referenced to the linked mastoids and high-pass filtered at 0.5 Hz. Consecutive zero-crossings were identified, and negative half-waves lasting 0.25–1 s were retained as slow waves. No minimum amplitude criterion was imposed, allowing the detection of relatively small and spatially restricted events. Because large, spatially coherent slow waves such as K-complexes are organized by ISF and may reflect arousal-related processes distinct from the local slow waves associated with conscious experience ^14^, these events were excluded from the present analysis. Large, spatially coherent slow waves likely to represent K-complexes were identified using a multichannel negative-envelope approach adapted from previous work ^62^. At each time point, EEG amplitudes were ranked across channels and the second to fourth most negative values were averaged to obtain a reference signal sensitive to widespread negative deflections while limiting the influence of extreme values at individual electrodes. Slow waves were detected in this reference signal using the same zero-crossing procedure applied to individual channels. Large-amplitude events were defined as reference slow waves whose negative-peak amplitude exceeded the median by more than five median absolute deviations (MADs; ^8,63^). Channel-wise slow waves whose negative peak occurred within ±50 ms of one of these large reference events were excluded from subsequent analyses. For each channel and awakening, slow-wave amplitude was calculated as the mean absolute negative-peak amplitude of the remaining events occurring during the final 60 s before awakening. Channel-wise values were then averaged across an a priori posterior ROI comprising 30 electrodes, selected based on previous evidence identifying posterior slow-wave activity as a key correlate of the presence of conscious experience during both NREM and REM sleep ^8–10^. The resulting posterior slow-wave amplitude was used for analyses of pre-awakening conscious experience.

Fast-spindle density was calculated over the same 60-s interval using the individualized spindle detection described above. For each channel and awakening, density was defined as the number of fast spindles occurring during this interval, expressed as events per minute. Slow-wave amplitude and fast-spindle density were subsequently averaged across channels to obtain a single estimate per awakening.

### Statistical analyses

Main statistical analyses were performed in MATLAB using generalized linear mixed-effects models (GLMEs). The primary predictors of interest were the two complementary measures of infraslow sigma fluctuations: ISF spectral centroid and ISF relative power. Although strongly correlated, these measures characterize the spectral distribution of ISF differently and may therefore differ in their sensitivity to noise and variations in spectral shape. Analyses were performed separately for each measure, allowing us to assess the robustness of associations across complementary estimates of ISF dynamics. For analyses of sleep activity immediately preceding awakening, the predictors of interest were instead posterior slow-wave amplitude and fast-spindle density, as defined above.

Continuous outcomes, including subjective sleep depth and dream immersiveness, were analyzed using Gaussian mixed-effects models. The predictor of interest was entered as a fixed effect together with experimental night, time of night (expressed in hours relative to midnight) and experimental protocol as covariates. Experimental night was included to account for habituation across repeated laboratory nights, time of night to account for systematic overnight changes related to sleep pressure and circadian influences, and protocol to account for potential differences between the two experimental protocols. Night and protocol were modeled as categorical variables and time of night as a continuous variable. Participant was included as a random intercept to account for repeated observations within individuals. Models followed the general form:

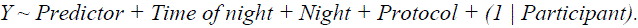

Differences between phenomenological report categories were assessed using binomial GLMEs with a logit link and the same fixed and random effects. Separate models were fitted for each relevant pairwise contrast and predictor. P values from pairwise comparisons were corrected for multiple testing using the false discovery rate (FDR) procedure ^64^.

To test whether the association between ISFs and perceived sleep depth was statistically accounted for by dream immersion, we performed multilevel within-subject indirect-effect analyses, with ISF as predictor, perceptual immersion as mediator, and sleep depth as outcome. ISF and immersion were decomposed into within– and between-participant components by person-mean centering, and the within-person indirect association was estimated as the product of the a and b paths. Models included protocol, experimental night, and time of night as covariates and participant as a random intercept. Confidence intervals for the indirect effect were estimated using 5,000 participant-level cluster-bootstrap iterations and were considered significant when the 95% percentile-bootstrap interval excluded zero. Analyses were performed separately for ISF relative power and weighted frequency, and the reverse pathway, with sleep depth as mediator and immersion as outcome, was tested as a directional sensitivity analysis.

## Data and code availability

The deidentified data generated in this study and the custom-made MATLAB codes used for data analysis and to reproduce main and supplementary figures and tables presented in this work have been deposited in the Zenodo database [https://doi.org/10.5281/zenodo.22998502].

## Author Contributions

Conceptualization: D.M., G.B.; Investigation: D.M., F.P., A.M., D.B., V.E.; Data curation: D.M., A.M., V.E., F.P., G.B.; Methodology: D.M., G.Y.T.L., R.Ba., R.Bo., G.B.; Formal analysis: D.M., G.B.; Visualization: D.M., G.B.; Supervision: R.Bo., G.B.; Funding acquisition: G.B.; Project administration: G.B.; Writing—original draft: D.M., G.B.; Writing—review and editing: All authors. All authors have read and agreed to the published version of the manuscript.

## Acknowledgments

This work was supported by an ERC Starting Grant (#948891; to G.B.) and a FARE2020 grant (#R2049C8YN3; to G.B.) of the Italian Ministry of University and Research (MUR). V.E. is supported by the Alexander von Humboldt Research Foundation. R.B. was supported by the Ministry of Innovation and Technology in Hungary (TKP2021-EGA-25 and TKP2021-NKTA-47). The funders had no role in the conceptualization, design, data collection, analysis, decision to publish, or preparation of the manuscript. The authors thank Mariachiara Amori, Giulia Avvenuti, Christina Bikeskou, Annkathrin Böke, Aikaterini Athina Bougoulia, Francesca Dalle Piagge, Isabella De Cuntis, Marie Degrave, Monica Di Giuliano, Tommaso Maccario, Lorenzo Meoli, Kim Mi Lande, Giorgia Mosca, Sıla Mutaf, Caterina Padreddii, Niccolò Pampaloni, Bianca Pedreschi, Giorgia Procissi, and Leila Salvesen, for their help with data collection and preprocessing.

