## Supplementary Materials for "Infraslow dynamics track subjective experience during NREM sleep"

* davide.marzoli@imtlucca.it
** giulio.bernardi@imtlucca.it

### Figure S1

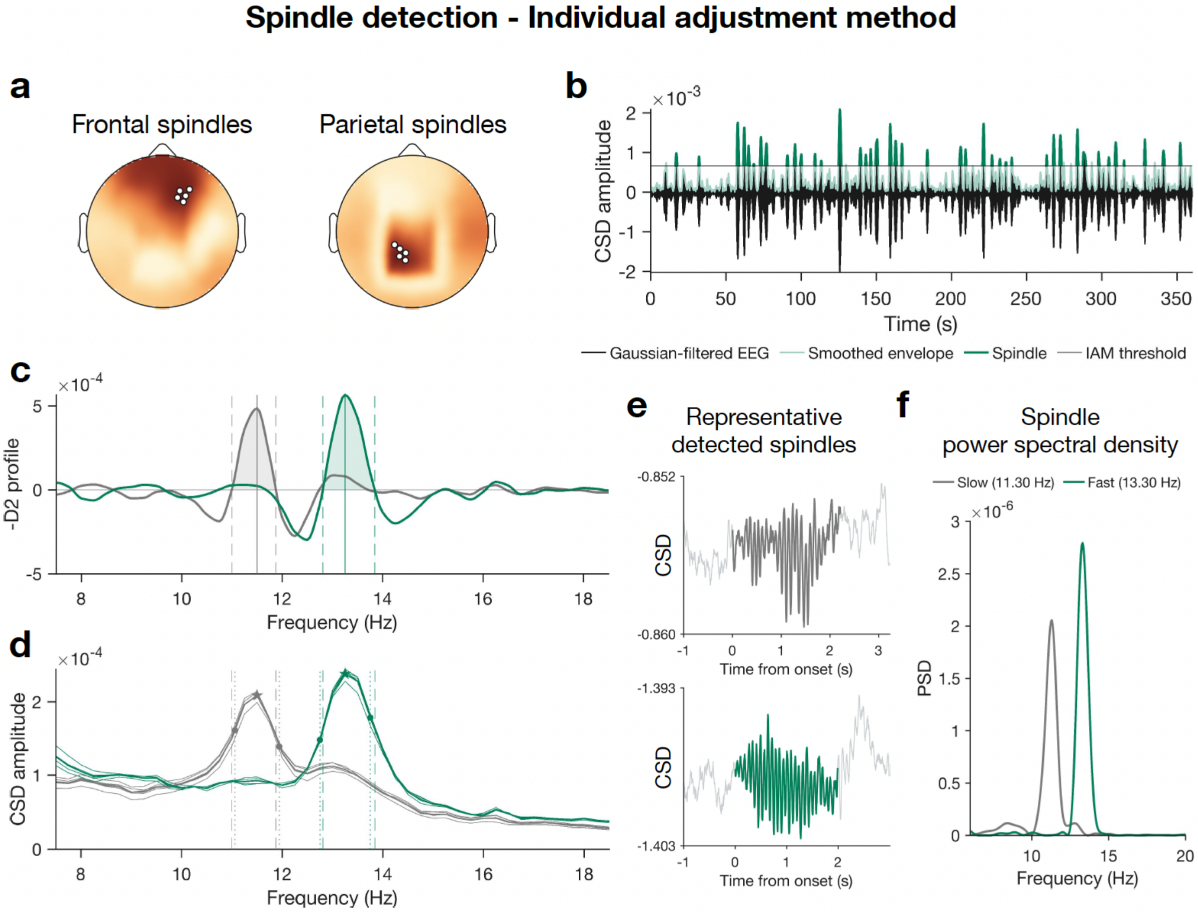


***Figure S1. Sleep spindle detection.*** *a, Scalp topographies and selected electrodes used for the detection of frontal spindles (gray) and fast spindles (green). White circles indicate the electrodes included in the corresponding frontal and parietal regions of interest. b, Representative segment illustrating spindle detection from the Gaussian-filtered EEG signal. The rectified amplitude envelope was compared with the IAM threshold derived from the corresponding amplitude spectrum; detected spindles are highlighted in green. c, Identification of candidate sigma-frequency intervals from the sign-inverted second derivative (−D2) of the amplitude spectra. Gray and green curves represent the frontal and parietal profiles, respectively; solid vertical lines indicate the peak frequencies, while the dashed lines indicate the −D2 zero crossings corresponding to the inflection points delimiting each candidate peak. d, CSD amplitude spectra from the selected frontal (gray) and parietal (green) channels. Thin traces show individual channels and thick traces their average. Stars indicate the identified spectral maxima. Dotted vertical lines indicate the original inflection points, whereas dashed lines indicate the final Gaussian-filter boundaries obtained after centering the corresponding frequency interval on the spectral maximum. e, Representative detected slow (top, gray) and fast (bottom, green) spindle events. Dark traces indicate the detected spindle interval, while lighter portions show the surrounding EEG signal. Time is expressed relative to spindle onset. f, Power spectral density (PSD) of the representative slow and fast spindles shown in e, illustrating distinct spectral peaks at 11.30 and 13.30 Hz, respectively.*

### Figure S2

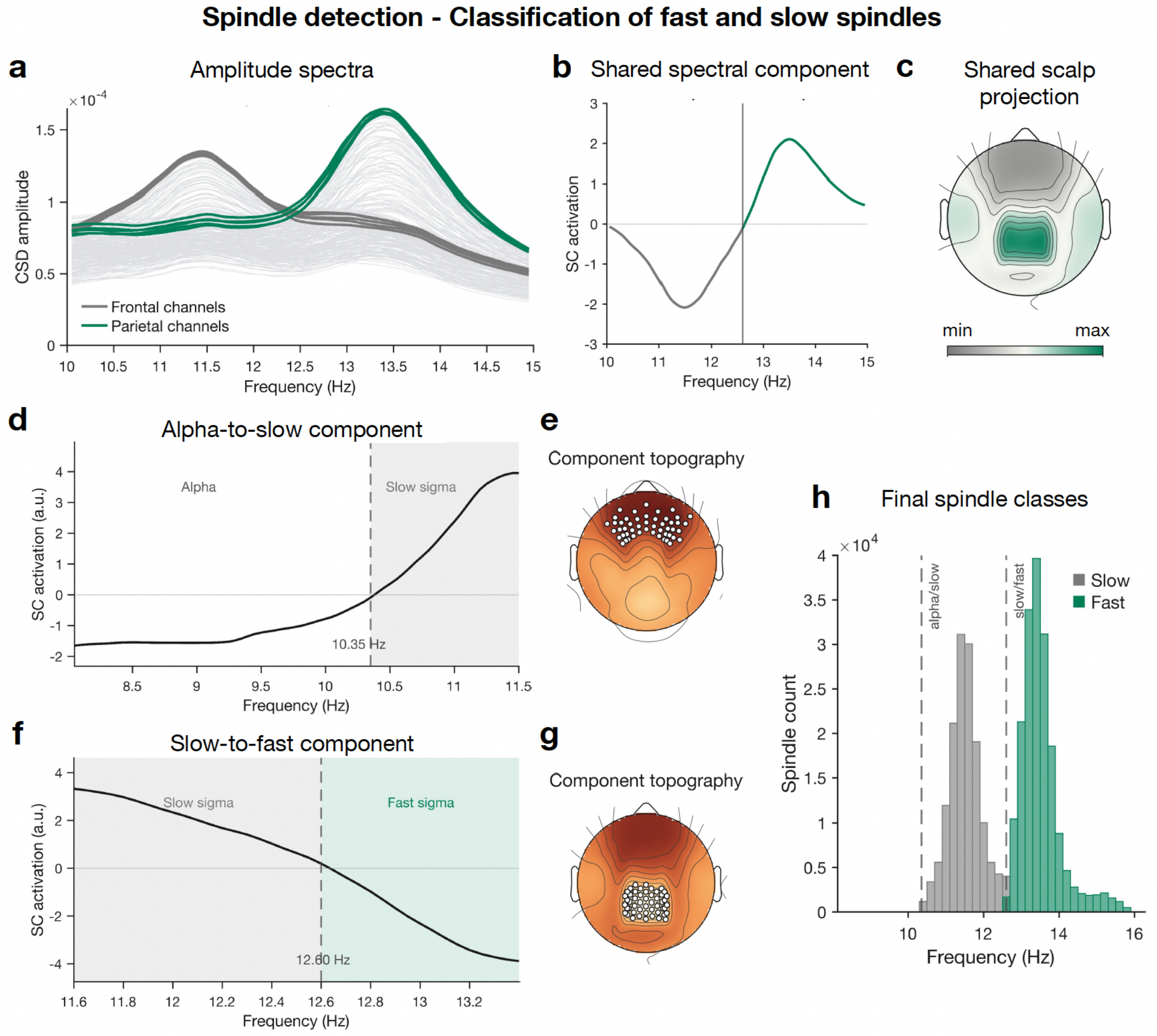


***Figure S2. Identification of slow and fast spindle frequency ranges using shared component analysis.*** *a, CSD amplitude spectra for a representative participant. Thin lines show individual channels, while thick gray and green lines highlight frontal and parietal spectral profiles, characterized by lower- and higher-frequency sigma peaks, respectively. b, Shared spectral component capturing the transition between these spatially distinct sigma patterns. The zero crossing marks the frequency at which the associated scalp distribution changes polarity defining the boundary between adjacent spectral regimes. c, Corresponding scalp projection, illustrating the topographical distribution of sigma frequencies captured by the component. d, Participant-specific component identifying the alpha-to-slow-sigma transition; the zero crossing at 10.35 Hz defines the lower boundary of slow sigma. e, Corresponding scalp projection; white circles indicate the channels selected for the slow-sigma ROI. f, Participant-specific component identifying the slow-to-fast-sigma transition; the zero crossing at 12.60 Hz defines the slow/fast boundary. g, Corresponding scalp projection; white circles indicate the channels selected for the fast-sigma ROI. h, Distribution of spindle peak frequencies after application of the individualized boundaries. Slow spindles are shown in gray and fast spindles in green.*

### Figure S3

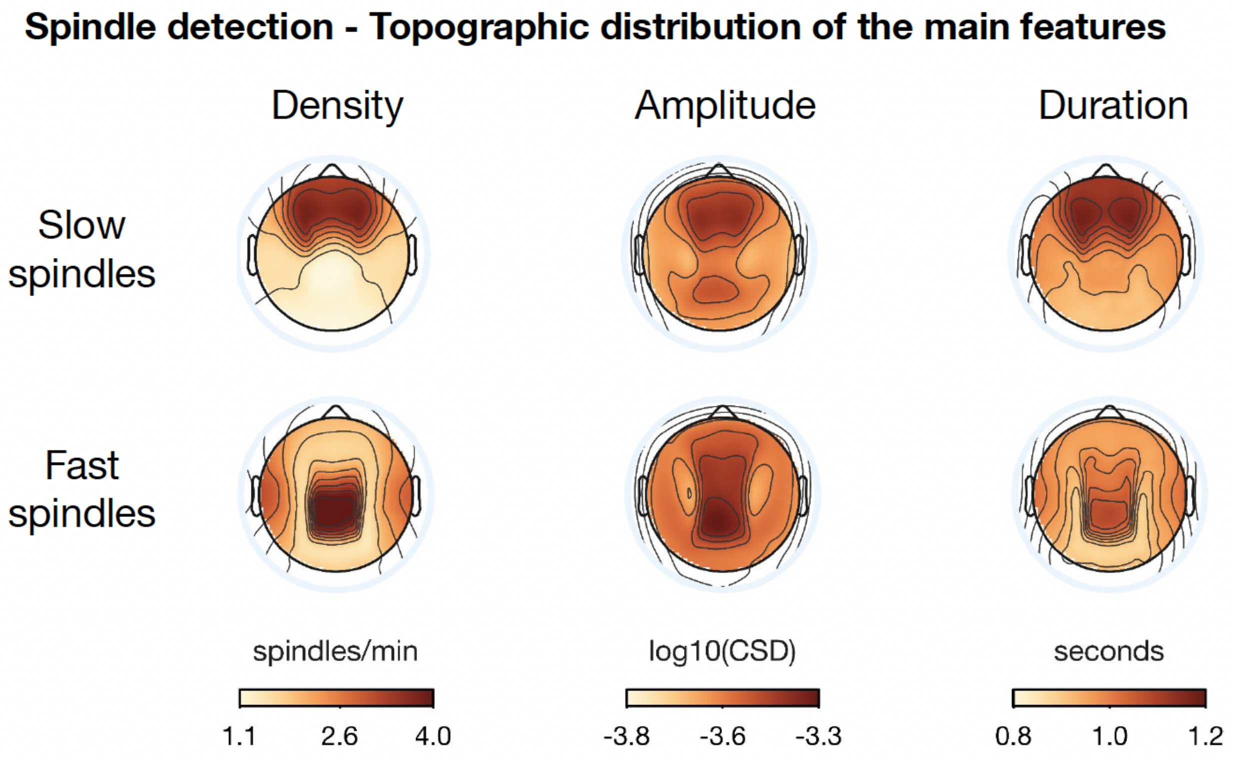


***Figure S3. Topographic distribution of slow- and fast-spindle features***. *Scalp distributions of spindle density (left), amplitude (middle), and duration (right) for slow (top) and fast (bottom) spindles. Slow spindles showed a predominantly frontal distribution, whereas fast spindles were maximal over centro-parietal regions. Density is expressed as the number of spindles per minute, amplitude as log10-transformed current source density (CSD), and duration in seconds. Color scales are shown separately for each spindle feature and are common to slow and fast spindles within each measure.*

### Figure S4

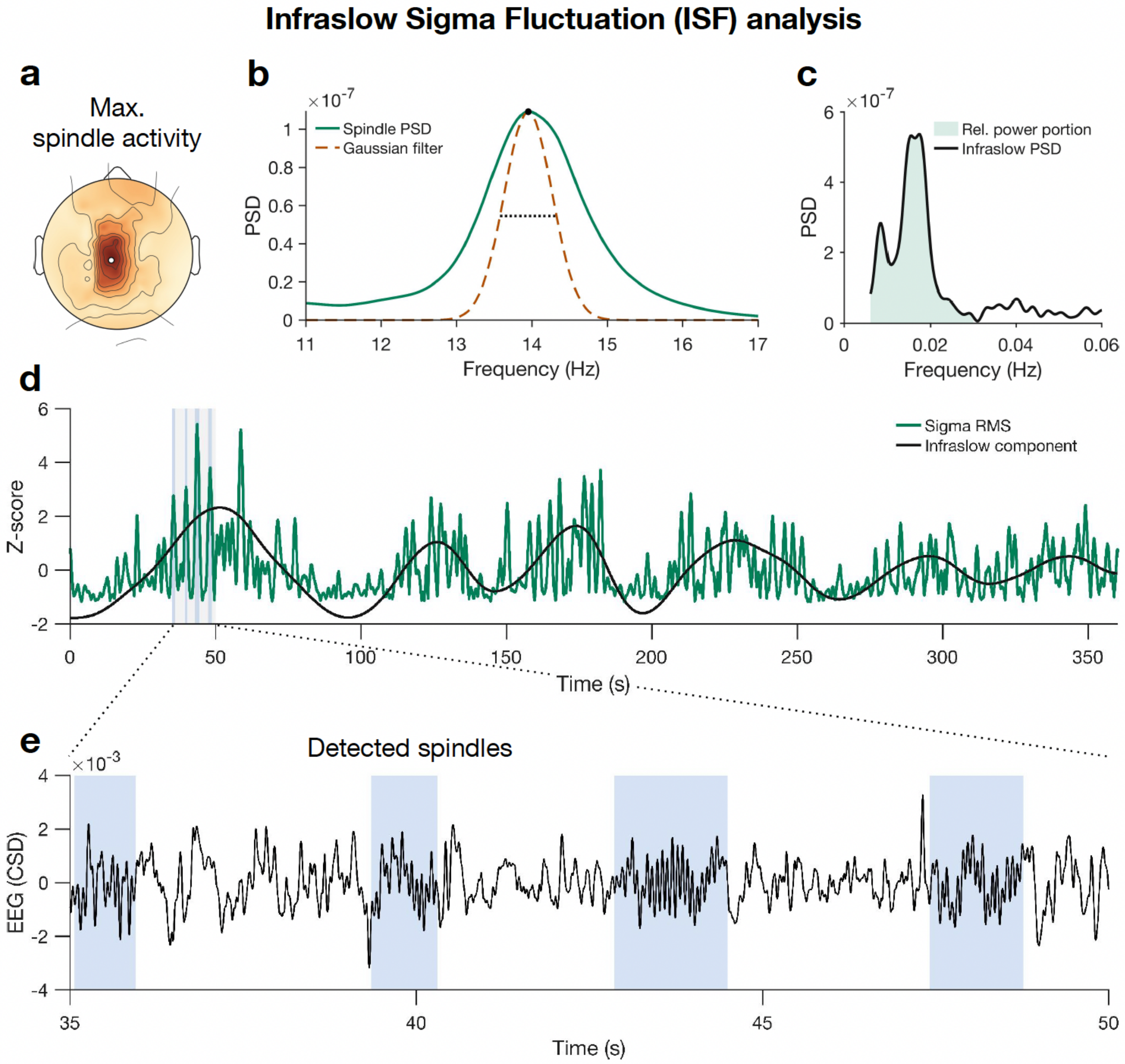



***Figure S4. Extraction and quantification of infraslow fluctuations in sigma activity.*** *a, Representative scalp distribution of spindle activity. The white marker indicates the channel showing maximal spindle activity, which was selected for the subsequent infraslow fluctuation analysis. b, Power spectral density (PSD) of spindle-derived activity at the selected channel (green) and Gaussian function centered on the individual spindle-frequency peak (orange dashed line; full width at half maximum, FWHM = 0.75 Hz). The black dot indicates the individual peak frequency, and the horizontal dotted line illustrates the FWHM used to define the frequency range for extraction of sigma activity. c, PSD of the infraslow sigma-RMS signal shown in d. The shaded area indicates the spectral range used to quantify ISF relative power. ISF weighted frequency was calculated from the spectral distribution within this range. d, Representative 6-min segment showing the temporal dynamics of sigma-band root-mean-square (RMS) activity (green) and the corresponding extracted infraslow fluctuation (black), expressed as z scores. e, Enlargement of the segment highlighted in d, showing the underlying EEG signal and individually detected spindle events (blue shaded intervals), illustrating how fluctuations in sigma RMS reflect the temporal clustering of spindle activity.*

### Figure S5

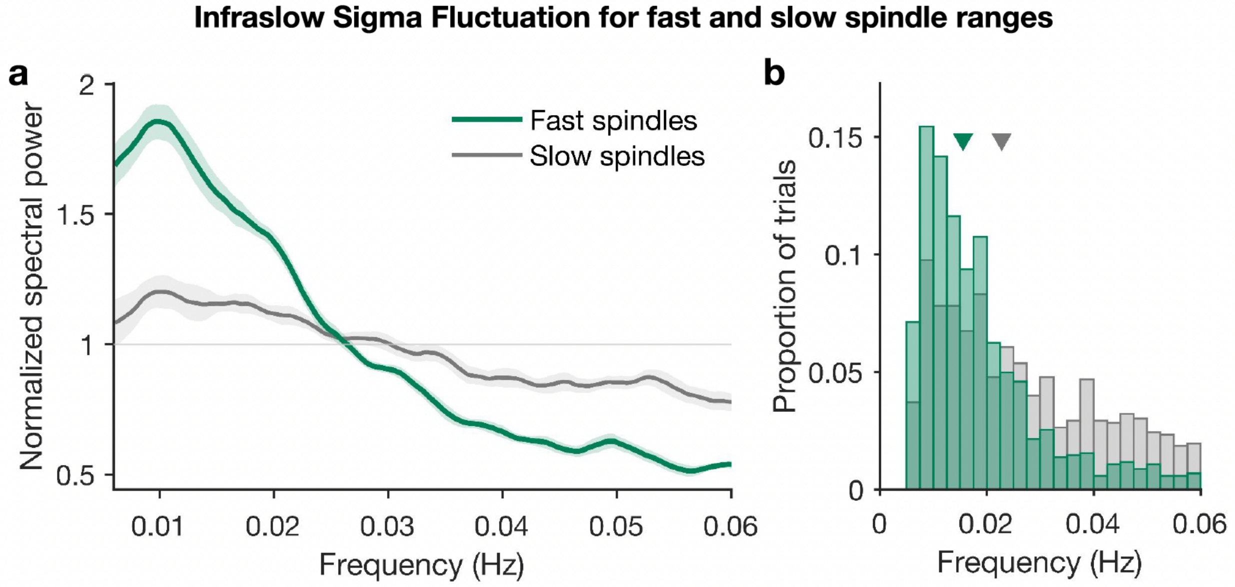



***Figure S5. Infraslow sigma fluctuations in the fast- and slow-spindle frequency ranges.*** *a, Normalized power spectra of infraslow fluctuations in sigma activity computed separately within the individualized fast- (green) and slow-spindle (gray) frequency ranges. Solid lines indicate the median normalized spectral power and shaded areas indicate the bootstrap-estimated standard error of the median. The horizontal line at 1 indicates the normalization reference. b, Distribution of ISF peak frequencies for fast- and slow-spindle activity across individual trials. Histograms show the proportion of observations in which the maximum ISF spectral power occurred at each frequency. Triangles indicate the mean ISF peak frequency for fast (green) and slow (gray) spindle activity. Note that the frequencies shown in b correspond to the spectral peak of the ISF and not to the weighted-frequency measure used in the main analyses.*

### Figure S6

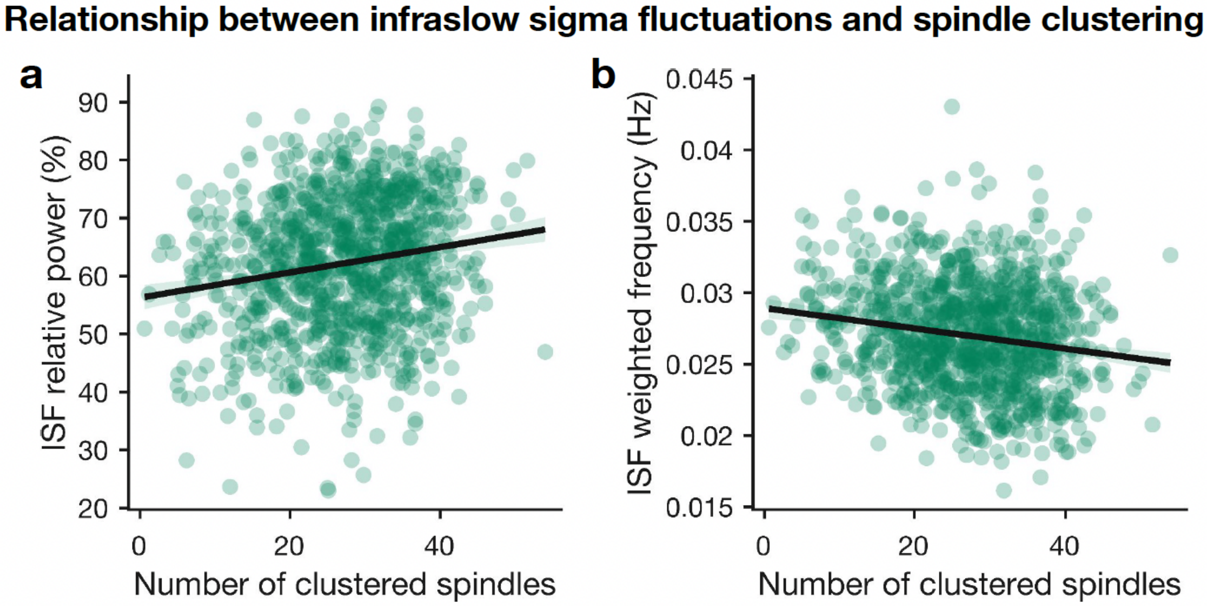


***Figure S6. Relationship between infraslow sigma fluctuations and spindle clustering.*** *Association between the number of clustered spindles and ISF relative power (a) and ISF weighted frequency (b). Spindles were classified as clustered when at least two consecutive events occurred within 6 s of each other. Higher numbers of clustered spindles were associated with greater ISF relative power and lower ISF weighted frequency, consistent with stronger and slower infraslow sigma fluctuations when spindle activity was more strongly clustered in time. Black lines show simple linear fits and shaded areas indicate 95% confidence intervals for visualization. Statistical inference was performed using GLME models including experimental night, time of night, and experimental protocol as covariates and participant as a random intercept. Greater temporal clustering of spindle events was associated with higher ISF relative power (a; $\beta = 0.36$, 95% CI $[0.27, 0.45]$, $P < 0.001$) and lower ISF weighted frequency (b; $\beta = -1.25 \times 10^{-4}$, 95% CI $[-1.56 \times 10^{-4}, -9.34 \times 10^{-5}]$, $P < 0.001$). These associations confirm that the spectral ISF measures capture the underlying temporal organization of individual spindle events, with greater spindle clustering corresponding to stronger and slower infraslow modulation of sigma activity.*

### Figure S7

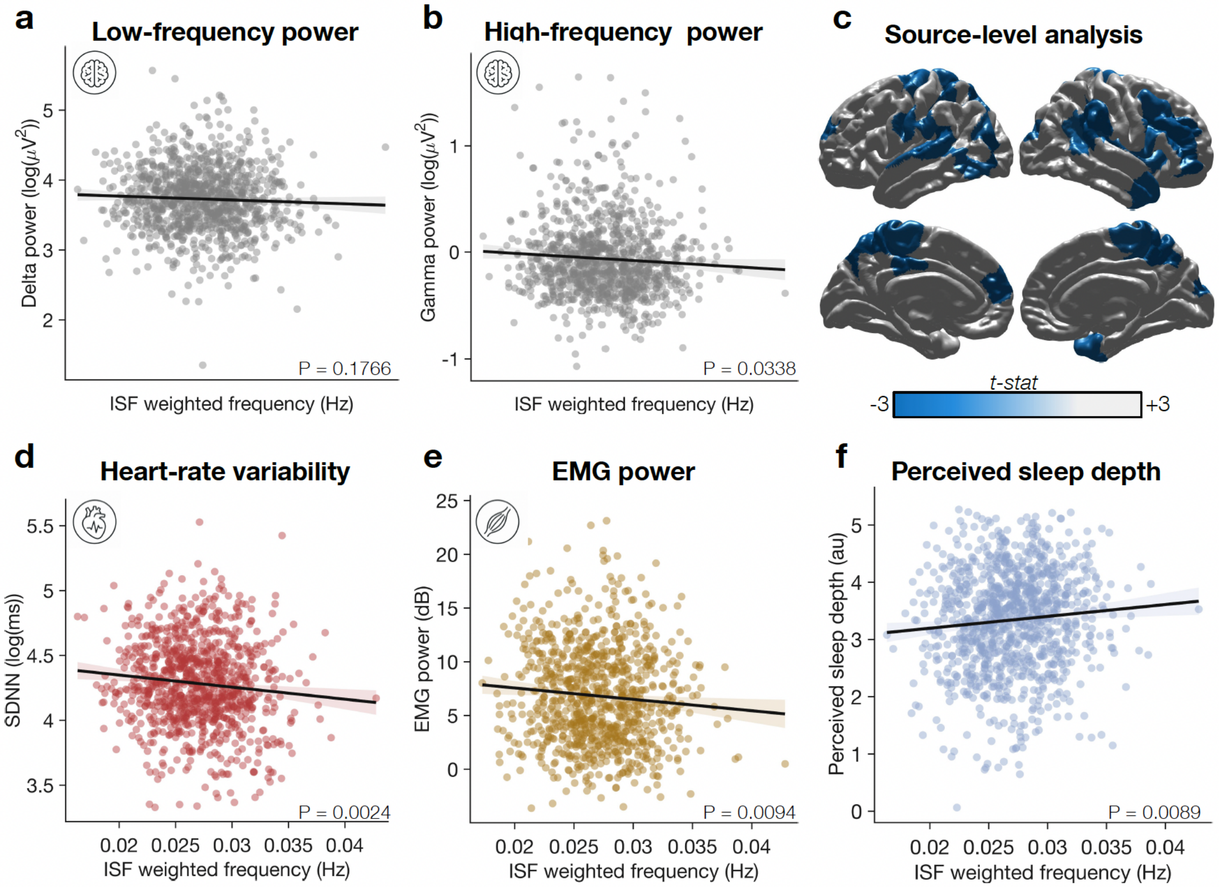


***Figure S7. ISF weighted frequency tracks physiological state and perceived sleep depth.*** *a,b, Relationships between ISF weighted frequency and whole-scalp low-frequency (delta, 0.5-4 Hz) (a) and high-frequency (beta-gamma, 20-50 Hz) (b) power, quantified using the median across electrodes. Higher ISF weighted frequency was associated with lower high-frequency power (*$\beta = -6.66$*, 95% CI* $[-12.80, -0.51]$*,* $P = 0.0338$*), but not with low-frequency power (*$\beta = -5.37$*, 95% CI* $[-13.17, 2.43]$*,* $P = 0.1766$*). c, Source-level distribution of the association between ISF weighted frequency and high-frequency (20–50 Hz) cortical activity (200 cortical parcels). Colors indicate t-statistics for parcels showing a significant negative association after one-tailed FDR correction across parcels (*$P < 0.05$*). d–f, Relationships between ISF weighted frequency and heart-rate variability (d), indexed by the standard deviation of normal-to-normal intervals (SDNN; log-transformed ms); EMG power (e, dB); and perceived sleep depth (f, Likert scale 1–5). Lower ISF weighted frequency was associated with higher SDNN (*$\beta = -9.14$*, 95% CI* $[-15.05, -3.24]$*,* $P = 0.0024$*), higher EMG power (*$\beta = -107.63$*, 95% CI* $[-188.83, -26.44]$*,* $P = 0.0094$*), and shallower perceived sleep (*$\beta = 19.64$*, 95% CI* $[4.93, 34.34]$*,* $P = 0.0089$*). Points represent individual observations; lines show model-estimated associations and shaded areas indicate 95% confidence intervals. Statistical inference was performed using GLME models including experimental night, time of night and experimental protocol as covariates, with participant as a random intercept. Plotted relationships are adjusted for these covariates and participant-specific random effects.*

### Figure S8

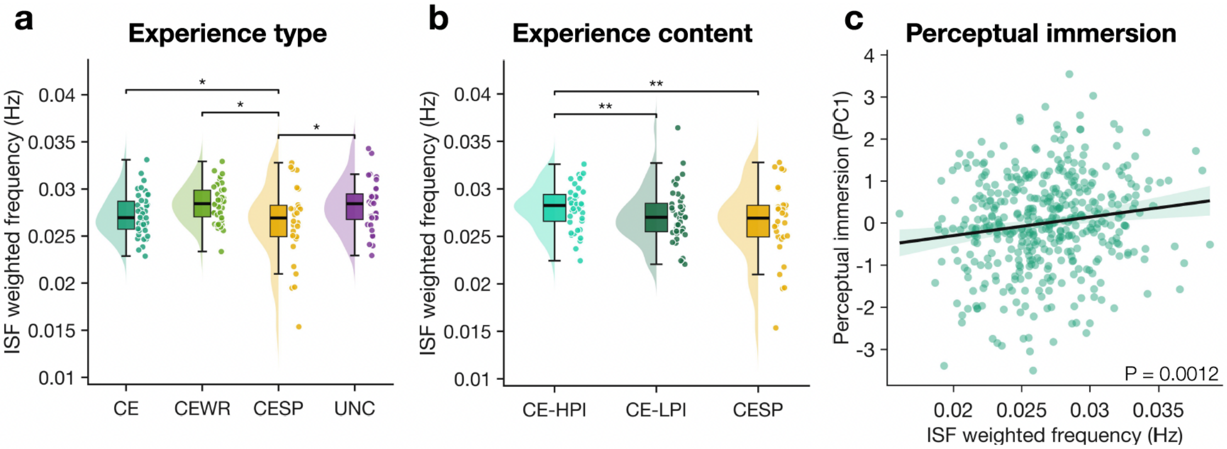


***Figure S8. ISF weighted frequency differentiates the quality of subjective experience during NREM sleep.*** *a, ISF weighted frequency according to experience type: conscious experience (CE), conscious experience without recall of content (CEWR), contentless conscious experience with a sense of presence (CESP), and unconsciousness (UNC). CESP showed lower ISF weighted frequency than CE ($\beta = 89.32$, 95% CI [22.58, 156.05], FDR-corrected $P = 0.020$), CEWR ($\beta = 99.07$, 95% CI [36.31, 161.83], $P = 0.012$), and UNC ($\beta = -121.70$, 95% CI [−213.87, −29.53], $P = 0.020$). CE and CEWR did not differ ($\beta = -22.68$, 95% CI [−63.19, 17.83], $P = 0.408$), and neither CE nor CEWR differed significantly from UNC (both $P > 0.4$). b, ISF weighted frequency according to experience content. Contentful conscious experiences were divided by a median split of perceptual immersion into high-perceptual-immersion (CE-HPI) and low-perceptual-immersion (CE-LPI) experiences and compared with CESP. CE-HPI showed higher ISF weighted frequency than CE-LPI ($\beta = 98.51$, 95% CI [44.77, 152.25], FDR-corrected $P = 0.0011$) and CESP ($\beta = 122.88$, 95% CI [49.12, 196.64], $P = 0.0017$), whereas CE-LPI and CESP did not differ ($\beta = 33.51$, 95% CI [−41.39, 108.42], $P = 0.3793$). In a and b, individual points represent participant-level values adjusted for experimental night, time of night and experimental protocol. Half-violin plots show the kernel-density distribution of participant-level values; boxes indicate the interquartile range (25th–75th percentiles), horizontal lines indicate the median, and whiskers extend to the most extreme observations within 1.5 times the interquartile range. Asterisks indicate significant pairwise comparisons after FDR correction: $*P < 0.05$, $**P < 0.01$. c, Relationship between ISF weighted frequency and perceptual immersion (PC1). Higher ISF weighted frequency was associated with greater perceptual immersion ($\beta = 51.38$, 95% CI [20.43, 82.33], $P = 0.0012$). Points represent individual observations; the line shows the model-estimated association and the shaded area indicates the 95% confidence interval. Statistical inference was performed using GLME models including experimental night, time of night and experimental protocol as covariates, with participant as a random intercept. The plotted relationship in c is adjusted for these covariates and participant-specific random effects.*

### Figure S9

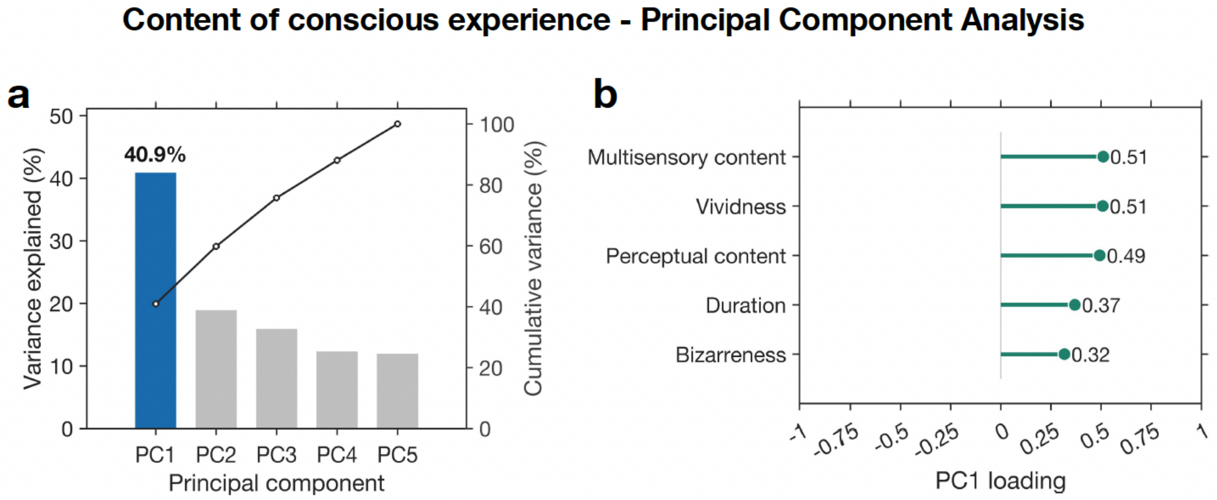


***Figure S9. Principal component analysis of conscious experience content.*** *a, Principal component analysis (PCA) of phenomenological features characterizing conscious experiences. Bars indicate the percentage of variance explained by each of the first five principal components, and the line indicates cumulative explained variance. The first principal component (PC1) accounted for 40.9% of the total variance. b, Loadings of the phenomenological variables contributing to PC1. PC1 showed positive loadings for multisensory content (0.51), vividness (0.51), perceptual content (0.49), duration (0.37), and bizarreness (0.32), indicating that higher PC1 scores characterize experiences with richer, more vivid, and more perceptually immersive content. PC1 was therefore used as an index of perceptual immersion in subsequent analyses.*

### Figure S10

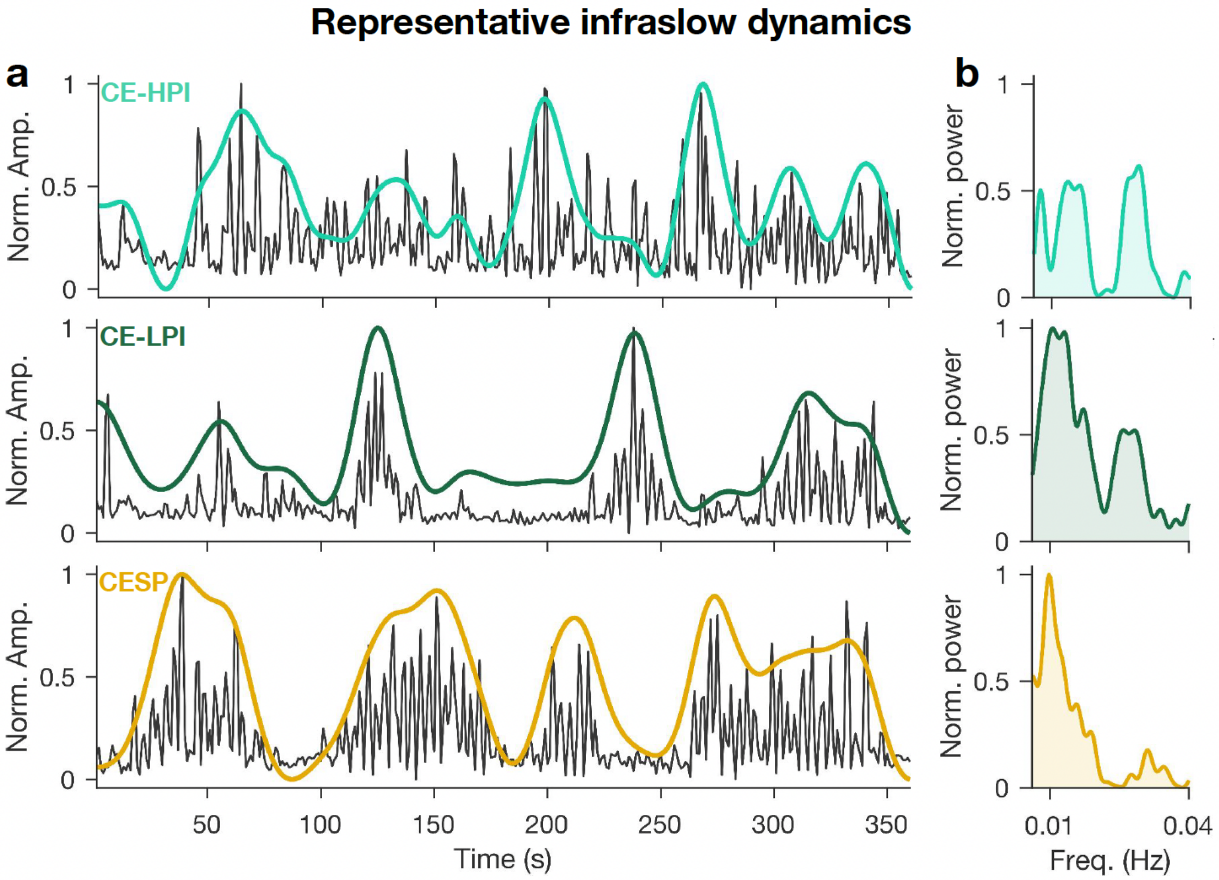


***Figure S10. Representative infraslow spindle dynamics across conscious-experience conditions**. a, Representative examples of infraslow spindle dynamics preceding reports of conscious experience with high perceptual immersion (CE-HPI; top), low perceptual immersion (CE-LPI; middle) and contentless conscious experience with a sense of presence (CESP; bottom). Black traces show normalized sigma-band RMS activity, whereas colored traces show the corresponding extracted infraslow fluctuation of spindle activity (ISF). b, Normalized power spectra of the ISF traces shown in a, illustrating differences in the strength and dominant frequency of the infraslow component across representative examples.*

### Figure S11

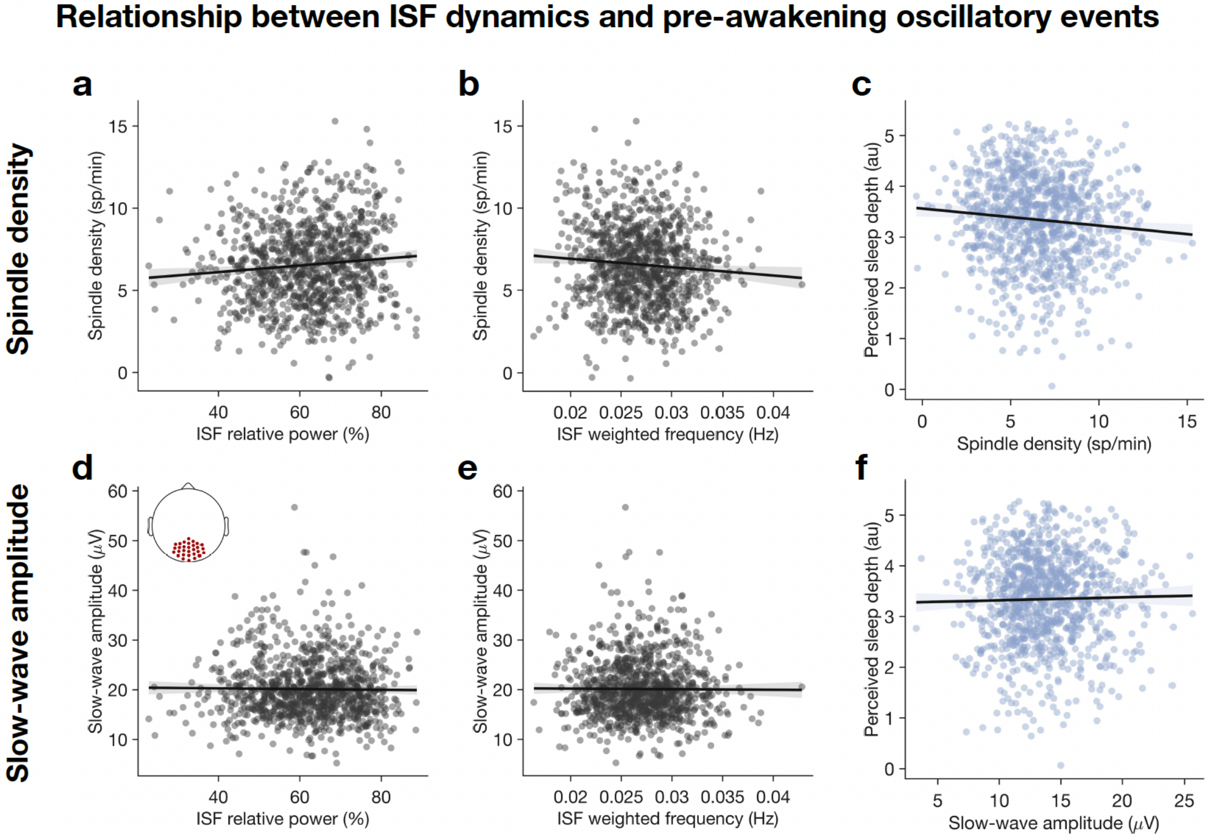



***Figure S11. Relationship between ISF dynamics, pre-awakening oscillatory events, and perceived sleep depth.*** *a,b, Relationships between spindle density during the final pre-awakening minute and ISF relative power (a) and weighted frequency (b) measured over the 6-min pre-awakening period. Greater spindle density was associated with higher ISF relative power (*$\beta = 0.022$*, 95% CI* $[0.008, 0.035]$*,* $P = 0.0014$*) and lower ISF weighted frequency (*$\beta = -57.54$*, 95% CI* $[-98.06, -17.02]$*,* $P = 0.0054$*), consistent with stronger and slower ISF dynamics accompanying greater spindle density. c, Relationship between spindle density and perceived sleep depth. Greater spindle density was associated with shallower perceived sleep (*$\beta = -0.033$*, 95% CI* $[-0.055, -0.011]$*,* $P = 0.0035$*). d,e, Relationships between posterior slow-wave amplitude during the final pre-awakening minute and ISF relative power (d) and weighted frequency (e). Slow-wave amplitude was associated with neither ISF relative power (*$\beta = 0.0079$*, 95% CI* $[-0.0103, 0.0260]$*,* $P = 0.3954$*) nor ISF weighted frequency (*$\beta = -17.64$*, 95% CI* $[-73.42, 38.14]$*,* $P = 0.5350$*). The scalp inset in d indicates the posterior region of interest used to quantify slow-wave amplitude. f, Relationship between posterior slow-wave amplitude and perceived sleep depth. Slow-wave amplitude was not associated with perceived sleep depth (*$\beta = 0.006$*, 95% CI* $[-0.010, 0.021]$*,* $P = 0.4663$*). Across panels, points represent individual observations; lines show model-estimated associations and shaded areas indicate 95% confidence intervals. Statistical inference was performed using GLME models including experimental night, time of night and experimental protocol as covariates, with participant as a random intercept. Plotted relationships are adjusted for these covariates and participant-specific random effects.*

### Table S1

| Indirect pathway | ISF measure | Indirect effect | | Direct effect | |
|---|---|---|---|---|---|
| | | $ab$ | ***95% CI*** | $c'$ | ***95% CI*** |
| ***ISF → immersion → sleep depth*** | Relative power | −0.0048 | −0.0085, −0.0013 | −0.0036 | −0.0130, 0.0054 |
| | Weigh. frequency | 15.69 | 4.40, 27.26 | 8.43 | −20.59, 36.81 |
| ***ISF → sleep depth → immersion*** | Relative power | −0.0037 | −0.0086, 0.0003 | −0.0139 | −0.0228, −0.0027 |
| | Weigh. frequency | 10.54 | −2.53, 25.87 | 46.77 | 11.21, 76.97 |

***Table S1. Within-subject indirect-effect analyses linking ISF dynamics, perceptual immersion, and perceived sleep depth**. Indirect associations were tested separately for ISF relative power and weighted frequency using participant-level within-subject analyses. The primary pathway tested whether perceptual immersion statistically accounted for the association between ISF dynamics and perceived sleep depth (ISF → immersion → sleep depth), whereas the alternative pathway tested an indirect association through perceived sleep depth (ISF → sleep depth → immersion). Values indicate the indirect association ($ab$) and the remaining direct association ($c'$) after accounting for the mediator, together with their 95% percentile bootstrap confidence intervals obtained from participant-level cluster bootstrap resampling (5,000 resamples). Indirect associations were considered supported when the 95% bootstrap confidence interval for $ab$ excluded zero. ISF, infraslow spindle fluctuation; CI, confidence interval.*
